# The Regulatory and Structural Architecture of Mendelian Disease Genes

**DOI:** 10.64898/2026.12.21.775857

**Authors:** Noam Hadar, Dvir Dahary, Yitzhak Pilpel

## Abstract

Clinical genetics classifies genes as dominant or recessive by pedigree, yet the biological basis remains unclear. Analyzing 128,564 pathogenic variants across 4,078 human autosomal genes, we establish inheritance mode as a bimodal property preserved across mammals, separating two distinct classes. Dominant genes are dosage-sensitive, strongly conserved, phylogenetically younger, and tightly regulated, encoding less compact regulatory and signaling proteins; recessive genes are dosage-tolerant, older, and less regulated, encoding compact, enzyme-enriched proteins prone to mutational destabilization. Protein architecture divides dominant genes into disordered “dominant loose” transcription factors and folded “dominant compact” proteins, which bifurcate into truncation-skewed, tumor-suppressor-enriched genes and missense-skewed, oncogene-enriched genes acting via gain-of-function, dominant-negative, or proteotoxic mechanisms. A classifier trained on biological features predicts inheritance mode (AUC=0.93) and uncovers 103 clinically dominant genes with recessive architectures, predominantly late-onset tumor suppressors and post-mitotic cardiac or neuromuscular disorders requiring genetic or environmental second hits. Grounding Mendelian inheritance in gene regulation and protein architecture reveals when clinical dominance masks recessive molecular mechanisms, informing variant interpretation and experimental modeling.

## INTRODUCTION

Although Mendelian inheritance has guided clinical genetics for over a century, the molecular principles that dictate whether a trait manifests dominantly or recessively remain incompletely understood. Uncovering these principles is critical for both biologists studying gene function and clinicians making diagnostic and reproductive decisions^1–4^. Highly impactful computational tools have been developed to assess variant pathogenicity^5–8^ by integrating features such as evolutionary conservation for the variant site, population allele frequency, and predicted effects on coding sequence and protein function^9^. Such predictions are very useful and interpretable in homozygous (or haploid species) contexts. Yet, in a diploid heterozygote they fall short of functional prediction, since dominant or recessive mode of inheritance determines phenotypic outcome. Models predicting mode-of-inheritance at the variant level^10–13^ demonstrate strong performance. However, they consistently rely on gene-level features such as evolutionary constraint and dosage-sensitivity as their most informative predictors^10–18^. This suggests mode of inheritance pattern is primarily determined at the gene level. A coherent, mechanistic framework to explain these tendencies underlying dominant versus recessive inheritance remains elusive.

From the biological perspective, the distinction between dominant and recessive inheritance reflects underlying molecular mechanisms implicated by specific genome variants. Recessive variants typically act through loss-of-function, requiring both alleles to be impaired for disease to manifest, often via reduced protein activity, destabilization, or degradation. These are commonly associated with metabolic disorders^19–21^, where reduced enzyme activity can be tolerated in heterozygotes^22^. In contrast, dominant variants may result in either gain-of-function effects, where a mutation confers new or enhanced activity, or from dominant-negative mechanisms, in which the mutant protein interferes with the function of the wild-type, or haploinsufficiency, where a single functional allele cannot meet physiological demand^20^. Dominant mechanisms are common in conditions like developmental disorders, often involving genes that regulate transcription, signaling, or cell growth^20,23,24^. Such genes tend to be highly intolerant to loss-of-function variants as well as to gene duplications or deletions, reflecting increased dosage sensitivity^14,25^. These mechanistic classes differ not only in their functional consequences but also in their protein structural profiles: gain-of-function and dominant-negative variants tend to preserve protein structure and cluster in functional domains, whereas loss-of-function and haploinsufficiency variants more often disrupt the fold and are distributed more broadly across the protein’s sequence^4,26^.

Clinicians, however, prioritize practical implications of genetic findings, such as diagnosis, disease management and health risk. Despite ongoing advancements in molecular genetics, medical practitioners still rely heavily on family pedigrees to assess inheritance mode and routinely refer to genes globally as “dominant” or “recessive”^3,18,27^. Consequently, heterozygote variants that predispose individuals to disease (e.g., cancer susceptibility alleles) are typically labeled dominant because they require medical attention, even if pathogenesis emerges only later in life^28^.

Bridging these clinical and biological perspectives requires answering fundamental questions: Can some disease-causing variants of the same genes be dominant while others are recessive, i.e. is inheritance mode a property of the gene or its individual variants? If inheritance mode is determined at the gene level, what features and mechanisms distinguish dominant from recessive genes and their encoded proteins? Resolving these questions requires a framework that captures clinical observations while providing an interpretable biological rationale.

Here, by analyzing 128,564 pathogenic variants across 4,078 human autosomal genes from ClinVar^29^ and OMIM^30^, we show that inheritance mode is a strongly bimodal, evolutionarily conserved gene property driven by dosage sensitivity, multilayered regulation, and protein architecture. We resolve dominant proteins into disordered (“dominant loose”) and globular (“dominant compact”) subclasses, with the latter bifurcating into truncation-skewed and missense-skewed groups. We then train an intrinsic biological classifier that exposes 103 clinically dominant genes with recessive architectures driven by genetic or environmental second hits^28^. Together, these findings establish a mechanistic framework reconciling clinical pedigree labels with underlying biology^28^.

## METHODS

### Variant Data Preparation and Annotation

Variant data were obtained from the ClinVar^29^ dataset (January 2026 release) and enriched with gene- and variant-specific annotations. In this study, we regard a *variant* as a unique sequence alteration recorded in ClinVar. We began by downloading the full ClinVar variant dataset (variant_summary.txt.gz, GRCh38 assembly) along with the corresponding XML VCV using an updated January 2026 release, which contains detailed per-variant attributes. Mode of inheritance (MOI) was assigned through a hierarchical annotation process. First, inheritance terms were extracted from OMIM^30^ (2024-11-24 version) phenotype identifiers linked to the variant. Second, if OMIM data were uninformative, we parsed the ClinVar ‘PhenotypeList’ free-text field for explicit annotations of “autosomal recessive” or “autosomal dominant.” Third, we queried the ‘ModeOfInheritance’ attribute within the ClinVar XML. Variants with non-autosomal inheritance designations (e.g., “Sporadic”, “Mitochondrial”, “Unknown mechanism”) or those associated with genomic imprinting^31^ (a total of 131 genes, listed in https://www.geneimprint.com/site/genes-by-species.Homo+sapiens.imprinted-All, 2025-12-28 version) were excluded. The final dataset was restricted to autosomal variants classified as “Pathogenic” or “Pathogenic/Likely pathogenic” that were mapped to a single human gene. Variants were categorized as “Autosomal dominant,” “Autosomal recessive,” or “Mixed” (if annotated as both).

### Dominant-Recessive Genic Score

To measure each gene’s bias toward dominant or recessive disease association, we counted the number of pathogenic variants annotated with each inheritance mode and computed a Dominant-Recessive Score (DRS) defined as:

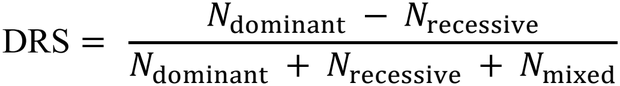

This score ranges from -1 (all variants within a gene are recessive) to +1 (all variants within a gene are dominant), with 0 representing genes with equal count of dominant and recessive variants. To assess statistical significance, we performed a two-sided binomial test comparing the observed counts to a 1:1 ratio (57,412 dominant variants vs. 59,698 recessive variants). Only genes with a statistically significant inheritance bias towards either recessive or dominant variants (Benjamini–Hochberg adjusted binomial *p* < 0.01) were retained for further analysis.

### Classification of mode of inheritance in human and orthologous genes

Autosomal genes with an adjusted binomial test *p* < 0.01 and DRS > 0.5 were classified as dominant, and those with an adjusted binomial test *p* < 0.01 and DRS < -0.5 as recessive. Genes without reported pathogenic variants were categorized as no-known-disease genes and used as background reference set.

For a comparison of mode of inheritance across orthologous genes in several animal species, cross-species gene-trait associations were obtained from the Online Mendelian Inheritance in Animals (OMIA) database^32^ and the Mouse-Genome-Informatics^33^ (MGI) data. For OMIA, entries annotated as “autosomal dominant” or “autosomal recessive” were downloaded. Mouse orthologs were evaluated using the MGI dataset (MGI_Geno_DiseaseDO.rpt), classifying genes associated exclusively with homozygous mutant genotypes as recessive and those observed with heterozygous mutant genotypes as dominant. In both datasets, genes exhibiting both dominant and recessive phenotypes within the same species were classified as “Dominant.” This classification was chosen because the capacity to manifest a phenotype in the heterozygote indicates that a single pathogenic allele is sufficient to cause disease (e.g., via haploinsufficiency or dominant-negative effects), distinguishing these genes from strictly recessive ones that tolerate 50% functional reduction. The dual classification of a gene as both dominant and recessive typically reflects the standard practice in animal modeling of characterizing the often more severe homozygous state (semi-dominance) rather than a distinct biological mechanism. Finally, only genes represented by at least two orthologs across species, including human, were retained for analysis.

### Genomic, evolutionary, regulatory and functional feature annotation

Constraint metrics, including per-gene loss-of-function and missense tolerance scores, were obtained from gnomAD^14^ v4.1 (gnomad.v4.1.constraint_metrics.tsv). We used the loss-of-function observed/expected upper bound fraction (LOEUF) as the intolerance metric for loss-of-function (LoF) variants and the missense observed/expected upper bound fraction (mis.oe_ci.upper) as the constraint metric for missense variants. When multiple transcripts existed for a gene, each with its own LOEUF, we retained for the gene the lowest value. Dosage sensitivity was assessed using pHaplo and pTriplo^25^ scores (1-s2.0-S0092867422007887-mmc7.xlsx).

Conservation scores were computed as the mean phyloP^34^. Per-nucleotide conservation scores calculated using 100 vertebrates (phyloP100way) were averaged across all unique genomic coordinates for CDS, 5’ UTR, and 3’ UTR features (UCSC hg38.refGene.gtf annotation), merging overlapping isoforms to prevent redundancy. Gene evolutionary ages were obtained from an analysis that assigned each human gene to one of 19 phylostrata based on its most phylogenetically distant ortholog^35^. These categories range from the oldest genes (with homologs in bacteria) to the most recent (primate-specific).

Gene expression specificity at the tissue and cell-type levels was assessed using Tau^36^ metrics (41467_2026_71279_MOESM3_ESM.xlsx). The number of unique coding transcripts was obtained from the UCSC hg38.refGene.gtf annotation by counting the number of mRNA reference sequences (starting with “NM_”).

The number of predicted miRNA targets per gene was obtained from TargetScanHuman v8^37^ (Predicted_Targets_Context_Scores.default_predictions.txt). Consensus mRNA stability estimates were derived from Agarwal & Kelley (2022)^38^ as the first principal component summarizing mRNA half-lives across 39 human decay datasets (13059_2022_2811_MOESM3_ESM.xlsx). Protein half-lives were obtained from Mathieson et al. (2018)^39^, using their high-confidence SILAC dataset (41467_2018_3106_MOESM5_ESM.xlsx) across multiple cell types and replicates; only values labeled as “good” and with R² ≥ 0.95 were retained, and valid measurements were averaged per gene. To characterize regulatory complexity, we used ENCODE SCREEN v4^40^ candidate cis-regulatory elements (cCREs), assigning features based on the closest protein-coding gene (GRCh38-Closest-Genes-PC.tsv).

Gene involvement in cancer was assessed using the COSMIC Cancer Gene Census (Cosmic_CancerGeneCensus_v103_GRCh38.tsv)^41^. Tumor suppressors were selected for having a “TSG” attribute in their “ROLE_IN_CANCER” column and germline association. Oncogenes were selected based on their appearance in the “ROLE_IN_CANCER” column. Gene phenotypic associations were assessed using Human Phenotype Ontology (HPO)^42^ data (phenotype_to_genes.txt; 2026-01-08 release).

Gene Ontology (GO) enrichment for biological processes (GO:BP) and molecular function (GO:MF) was performed using g:Profiler^43^ (last update on April 2026), excluding electronic annotations and applying FDR correction (Benjamini–Hochberg, adjusted p < 0.01). Protein–protein interactions (PPIs) were assessed using the STRING v12.0 database^44^ (9606.protein.links.v12.0.txt.gz), retaining only high-confidence interactions (combined score ≥ 700), and the number of interaction partners was calculated per protein. Membership in human protein complexes was determined using the CORUM^45^ v5.1 manually curated dataset (corum_humanComplexes.txt).

### Protein structural modeling, stability and subcellular localization

Structural features were extracted from AlphaFold^5^ v4.0 models (UP000005640_9606_HUMAN_v4.tar) to match AlphaMissense^46^. Computed features included: per-residue predicted Local Distance Difference Test (pLDDT) scores from AlphaFold and solvent-accessible surface area (SASA), calculated using FreeSASA^47^ v2.2.1. Protein models exceeding 2,700 amino acids (208 out of 20,504) were excluded from comparative analyses, as AlphaFold represents them as overlapping fragments of 1,400 residues.

FoldX^48^ v5.1 was used to estimate the ΔΔG of each variant upon amino-acid replacement using the BuildModel protocol applied to AlphaFold-predicted structures. To assess gene-level mutational tolerance, we computed the mean ΔΔG across all ClinVar-annotated benign, dominant, or recessive variants for each gene with an available AlphaFold structure. Due to occasional mismatches between AlphaFold and UniProt protein sequences, only structures with >99% sequence similarities were included in the analysis (18,897).

Structure stability (ΔG) was calculated using the FoldX *Stability* command following side-chain repair and energy minimization via *RepairPDB*. Importantly, proteins annotated as transmembrane or intramembrane via UniProt subcellular localization data were first oriented in a lipid bilayer using PPM 3.0^49^ prior to minimization, and all subsequent FoldX commands for these targets were executed with the membrane environment flag enabled.

To perform an *in-silico* alanine-scan (i.e. mutating each non-alanine residue into alanine), we used FoldX’s AlaScan function to calculate each gene’s fraction of sensitive positions (ΔΔG > 1 kcal mol⁻¹). Consistent with our stability calculations, structures annotated as membrane proteins were first oriented in a simulated lipid bilayer using PPM 3.0^49^ prior to scanning. An analogous analysis was performed for all missense variants in AlphaMissense^46^ using the FoldX BuildModel protocol.

Main subcellular localization data were obtained from Human Protein Atlas^50^ v25.0 (subcellular_location.tsv) excluding proteins annotated with “Uncertain” reliability.

The number of known phosphorylation sites per protein was obtained from dbPTM^51^ 2025.

Structural preferences of pathogenic mutations were assessed using a robust Z-score, calculated for each gene by comparing the raw pLDDT scores of pathogenic missense variants against the whole-protein median. For genes with at least three pathogenic variants, this preference score was derived from the mean pLDDT of the variants normalized by the Median Absolute Deviation (MAD) of the protein’s structural distribution.

### Machine Learning Prediction of Gene Predominant Inheritance Mode

Among the features used for prediction, we included structural metrics derived from AlphaFold models^5^, including length and solvent-accessible surface area^47^.

Predicted-Dominant-Recessive-Score (predicted DRS) was generated using an XGBoost classifier (v2.1.3), trained on genes with significant DRS values, as defined above. Model training was based on 12 features listed in Supplementary Table S6. Gene inclusion in the model required that they are annotated for loss-of-function intolerance (LOEUF) and for surface-area/length ratio. The model was configured with the following hyperparameters: 300 estimators, learning rate = 0.05, maximum depth = 5, subsample = 0.8, colsample_bytree = 0.8, reg_alpha = 0.0, reg_lambda = 1.0, missing = numpy.nan, random_state = 0 and the validation metric set to logloss.

Predicted probabilities were converted into continuous predicted DRS values using the transformation predicted-DRS = 2p – 1, where *p* denotes the predicted probability of a dominant classification. Prediction confidence was defined as |predicted DRS|. Leave-one-out cross-validation (LOOCV) was applied to all genes with known DRS values: for each gene, a model was trained on the remaining genes with known DRS and used to predict its inheritance label. Model interpretability was assessed using SHAP (SHapley Additive exPlanations; v0.46.0). A final model, trained on the full dataset using the same hyperparameters, was used to assign predicted DRS values to an additional 17,476 autosomal genes lacking DRS.

## RESULTS

### Genome-wide quantitative analysis formalizes the clinical heuristic of dominant and recessive genes

To quantify inheritance bias across human genes, we devised the Dominant-Recessive Score (DRS; Figure 1A), a metric reflecting the ratio of dominant to recessive pathogenic ClinVar variants per gene. Applying this score to 4,078 autosomal genes with a total of 128,564 variants (57,412 of which were tagged as ‘dominant’, 59,698 as ‘recessive’ and 11,454 as both), we identified 1,490 genes (36.54%) with statistically significant bias (binomial FDR adjusted *p*<0.01, requiring at least 10 variants per gene). The remaining genes largely failed to reach statistical significance due to a low total number of known pathogenic variants, rather than a balanced mix of dominant and recessive variants (Supplementary Figure S1; Supplementary Table S1). The resulting distribution was strongly bimodal (Figure 1A), with genes clustering near +1 (all or nearly all variants in the gene are dominant) or -1 (all or nearly all variants in the gene are recessive) and only a few near zero (equal number of dominant and recessive variants in a gene), confirming that individual genes rarely harbor comparable numbers of dominant and recessive variants. For further analyses, we defined the set of dominant genes (DRS > 0.5; *n*=497) and the set of recessive (DRS < –0.5; *n*=956) genes. Autosomal genes without reported pathogenic variants served as a no-known-disease reference group (*n*=15,429).

**Figure 1.**
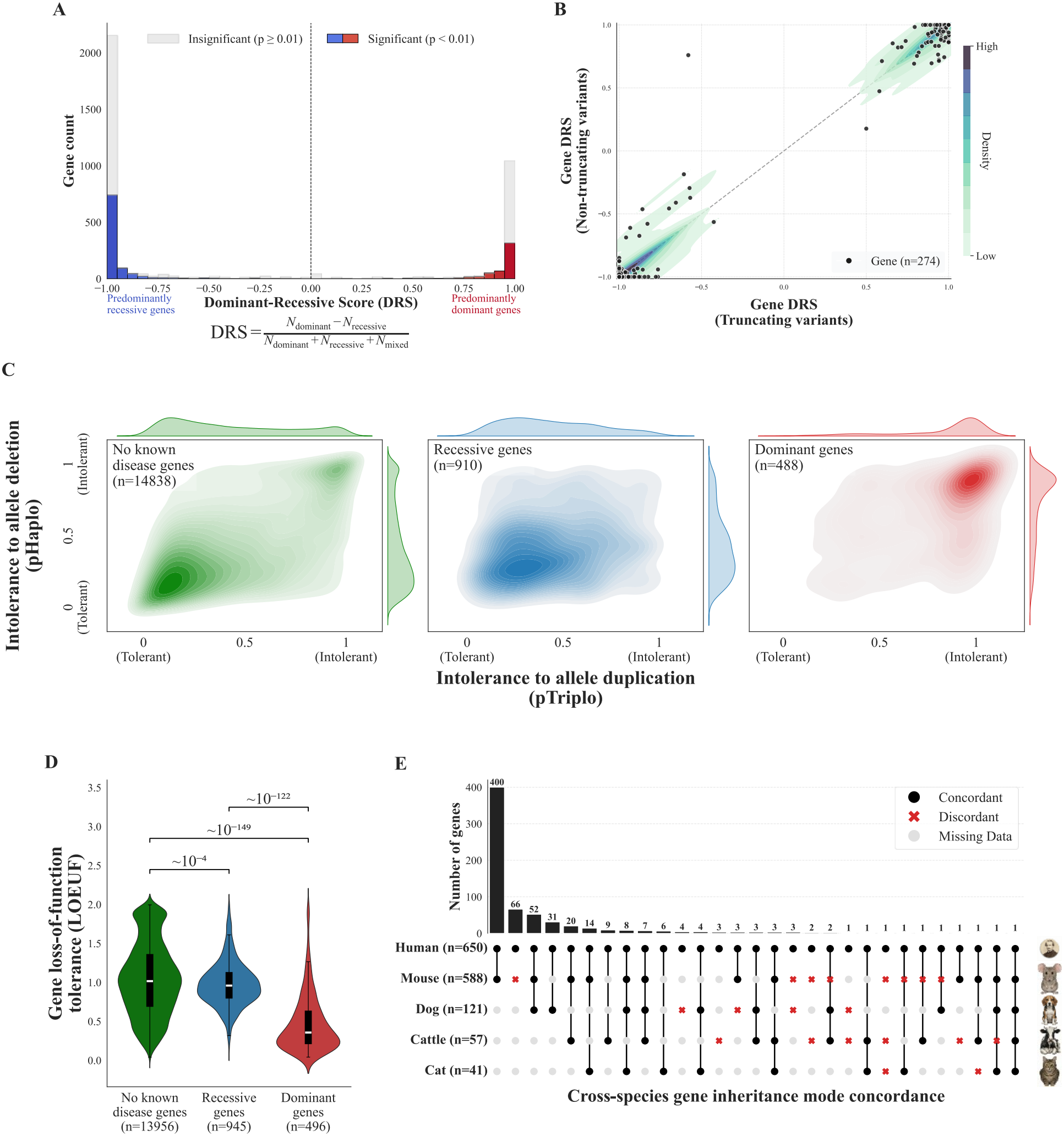
Dominance and recessiveness are intrinsic gene properties. **(A)** Distribution of Dominant-Recessive Scores (DRS) among human disease genes. The histogram displays the distribution of gene-specific scores, ranging from -1 (purely recessive, blue) to +1 (purely dominant, red). Solid gradient bars represent genes with a statistically significant inheritance bias (Binomial test, FDR-adjusted *p* < 0.01). Hollow grey bars represent genes that did not reach statistical significance. **(B)** Scatter plot where each gene is represented as a dot, comparing DRS values calculated using only truncating variants (frameshift, stop gained, splice donor/acceptor, start lost; x-axis) versus only non-truncating variants (missense, synonymous, inframe deletions/insertions; y-axis). **(C)** Dosage sensitivity scores (*Collins et al. 2022*) for allele deletion (pHaplo) and duplication (pTriplo), shown as two-dimensional kernel density plots with marginal distributions for each score on the corresponding axis. **(D)** Loss-of-function (LoF) intolerance scores (LOEUF), representing the ratio of observed to expected LoF mutations from the gnomAD database. Values range from 0 (highly intolerant to LoF variants) to 1 (tolerant) to 2 (observed LoF variant count exceeds expectation). Comparisons were performed using two-sided Mann-Whitney U tests. Benjamini-Hochberg-adjusted p-values are indicated above brackets. **(E)** Cross-species concordance of gene inheritance modes. An UpSet plot visualizes the conservation of inheritance modes between humans and four other mammalian species: Mouse (*Mus musculus*), Dog (*Canis lupus familiaris*), Cattle (*Bos taurus*), and Cat (*Felis catus*). Connected black dots indicate species sharing the same inheritance mode as humans for a given gene set. Red crosses denote a mismatch (divergence) in inheritance mode, while grey dots indicate missing data. The top bar chart quantifies the number of genes in each conservation category.

Importantly, when calculating the DRS separately for truncating (frameshift, stop gained, splice donor/acceptor, start lost) and non-truncating (missense, synonymous, inframe deletions/insertions) variants, the two scores were highly concordant per gene (Figure 1B). For the 274 genes with a sufficient number of variants to yield a significant DRS of each kind, the inheritance mode agreed for the two variant classes, confirming that mode of inheritance is an intrinsic gene property, that is independent of the specific mutation type.

Clinical databases such as ClinVar and OMIM might be susceptible to ascertainment bias, where prior knowledge of a gene’s inheritance pattern can disproportionately drive the reporting and classification of subsequent variants. To mitigate this potential self-reinforcing concern, we evaluated our gene sets against external, human population-scale datasets that are not subject to annotation bias, in order to assess loss-of-function intolerance, dosage sensitivity, and the evolutionary consistency of inheritance modes across other mammalian species. This independent evaluation revealed distinct functional and evolutionary constraints associated with genes belonging to each inheritance mode. Notably, while our set of recessive genes tolerate copy-number variations (both gain and loss of a gene copy), our dominant genes set displays strict dosage sensitivity, being intolerant to both allele deletions and duplications (Figure 1C; Allele duplication intolerance scores: Dominant median = 0.89, Recessive median = 0.38, Mann-Whitney U test *p*<10^−100^; Allele deletion intolerance scores: Dominant median = 0.95, Recessive median = 0.40, Mann-Whitney U test p<10^−116^)^25,52,53^. Furthermore, our dominant genes are significantly less tolerant, compared to our set of recessive genes, to loss-of-function variants in the human population (Figure 1D; lower LOEUF scores are less tolerant; Dominant median = 0.36, Recessive median = 0.96, Mann-Whitney U test *p*<10^−121^)^14^. Yet recessive genes remain slightly more loss-of-function-constrained than non-disease-associated genes (*p*∼10⁻⁴, Cohen’s *d* = -0.14), consistent with purifying selection on subclinical heterozygous effects^54^. Interestingly, the background gene set that are not known to be associated with a monogenic disease show a clear correlation between tolerance to copy gain and copy loss^25^, and while most genes in that set are tolerant to both types of dosage change, some are intolerant to both, and they might contain putative unannotated dominant genes.

To further confirm inheritance mode is a gene-level feature, we analyzed 650 orthologous genes with known disease phenotypes across five mammalian species (Figure 1E). Inheritance modes are highly concordant, with 570 showing the same mode of inheritance in at least one other mammal while only 80 do not show such concordance. This preservation significantly exceeds random expectation (Permutation test *p*<10⁻⁴; OR=53.20, Fisher’s exact test *p*=1.09×10⁻^92^), demonstrating that inheritance mode is an intrinsic, evolutionarily constrained property of the gene and its encoded protein.

Having established a set of dominant and recessive genes we turned to examine features that differentiate between genes belonging to the two sets. We started from gene expression regulation. The extent of regulation, e.g. number of regulators and length of regulatory regions^36^, serves as important proxies. We found that dominant genes exhibit a significantly expanded and highly conserved regulatory architecture (Figure 2; Supplementary Figure S2). Dominant genes possess longer 5’ and 3’ UTRs, indicating they are subject to intense purifying selection^55^, exceeding the conservation differential between dominant and recessive genes observed in coding regions^56^ (Mann-Whitney U test: 3’ UTR Cohen’s *d*=1.37, 5’ UTR *d*=0.83, CDS d=0.77; all *p*<10^−39^). Dominant genes are associated with significantly more promoter-like-sequences (manifested as potential alternative transcriptional start sites), i.e. 5 Promoter-like-sequences on average per dominant gene, compared to 4 for recessive genes. Dominant genes are regulated by more transcription factors, enhancers^57^, and miRNA target sites than their recessive counterparts. Consistent with this tight control^58^, dominant gene products, both mRNA and protein, display shorter half-lives, a hallmark of responsive systems requiring rapid turnover as means of sensitive regulation. Proteins encoded by dominant genes are engaged in more protein interactions, heterocomplexes and protein phosphorylation sites.

**Figure 2:**
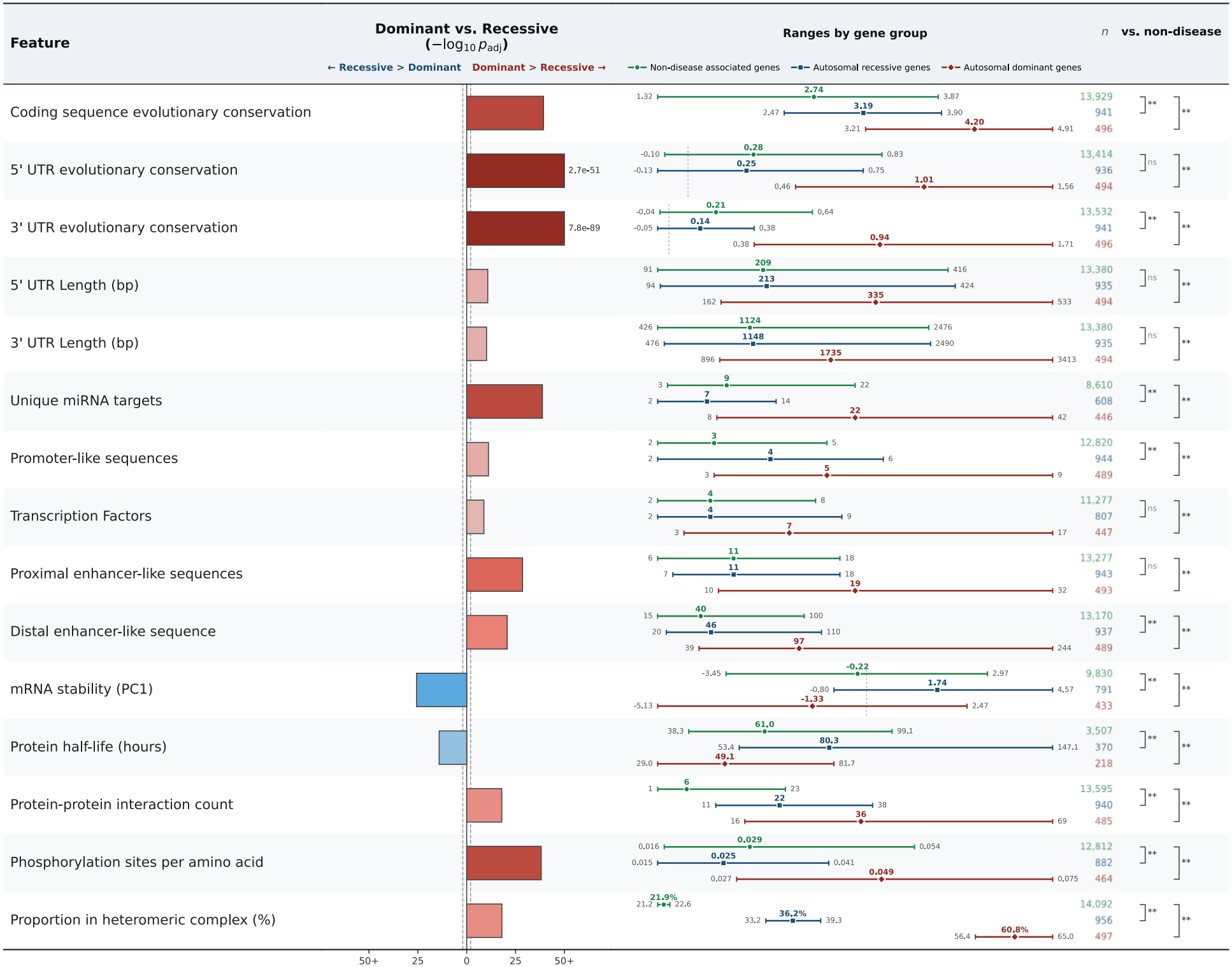
Dominant genes have an expanded and highly conserved regulatory architecture. Gene-level features of autosomal dominant, autosomal recessive and non-disease-associated genes. Middle, signed −log₁₀ adjusted *p*-values for dominant versus recessive genes (two-sided Mann–Whitney U test; Fisher’s exact test for complex membership); bars point towards the group with higher values, and dashed lines mark adjusted *p-value* = 0.01. Bars that run past the axis are labelled with their exact *p*-value. Right, median and interquartile range per group, each row on its own scale (complex membership: percentage with Wilson 95% CI); *n*, genes with data. Brackets show comparisons with non-disease-associated genes: ns, adjusted *p-*value > 0.01; *adjusted *p*-value ≤ 0.01; **adjusted *p*-value ≤ 0.001. All *p*-values were Benjamini–Hochberg corrected. Feature data were derived from 100-vertebrate phyloP alignments (evolutionary conservation), TargetScan (microRNA targets), ENCODE (regulatory elements), the consensus mRNA half-life principal component (PC1; Agarwal & Kelley, 2022), SILAC-based protein half-life measurements (Mathieson et al., 2018), STRING (protein–protein interactions), dbPTM (phosphorylation sites) and CORUM (complex participation). UTR, untranslated region.

Collectively, the DRS metric effectively segregates the genome into two gene sets: dominant genes are dosage-sensitive, loss-of-function intolerant, and highly regulated; versus recessive genes, which are more dosage-insensitive, more permissive to loss-of-function variants, and subject to less regulatory control. Across most regulatory and functional properties, recessive genes resemble non-disease genes while dominant genes diverge significantly. However, for protein-level features, such as protein-protein interactions and complex formation, values follow a stepwise increase, peaking in dominant genes and remaining elevated in recessive genes compared to the non-disease baseline.

### Dominant disease proteins partition into two subclasses with distinct structural, functional, evolutionary, and mutational profiles

Dominant proteins’ 3D structures have a markedly higher surface-to-length ratio compared to recessive proteins with a striking bi-modality (Figure 3A). To further assess the structural bimodality of dominant proteins, we applied Gaussian mixture modeling to their surface-area-to-length distribution, which strongly favored a two-component fit over a unimodal Gaussian (Bayesian information criterion difference, ΔBIC=85.14; bootstrap likelihood ratio test with 2,000 replicates, LLR=103.61, *p*=0.0005; Figure 3B). Using a posterior probability threshold of 0.7, this separated dominant proteins (*n*=471) into a compact subgroup (55.2%, *n*=260) and a loose one (36.5%, *n*=172), with 8.3% remaining ambiguous (*n*=39). Notably, recessive proteins are significantly more compact than even the dominant compact subgroup (median ln(Surface-area/Length)=4.11, 60.97 Å²/residue, vs. 4.25, 69.87 Å²/residue); Mann-Whitney U test, *p*=6.46×10^−7^; Cohen’s *d*=0.24).

**Figure 3.**
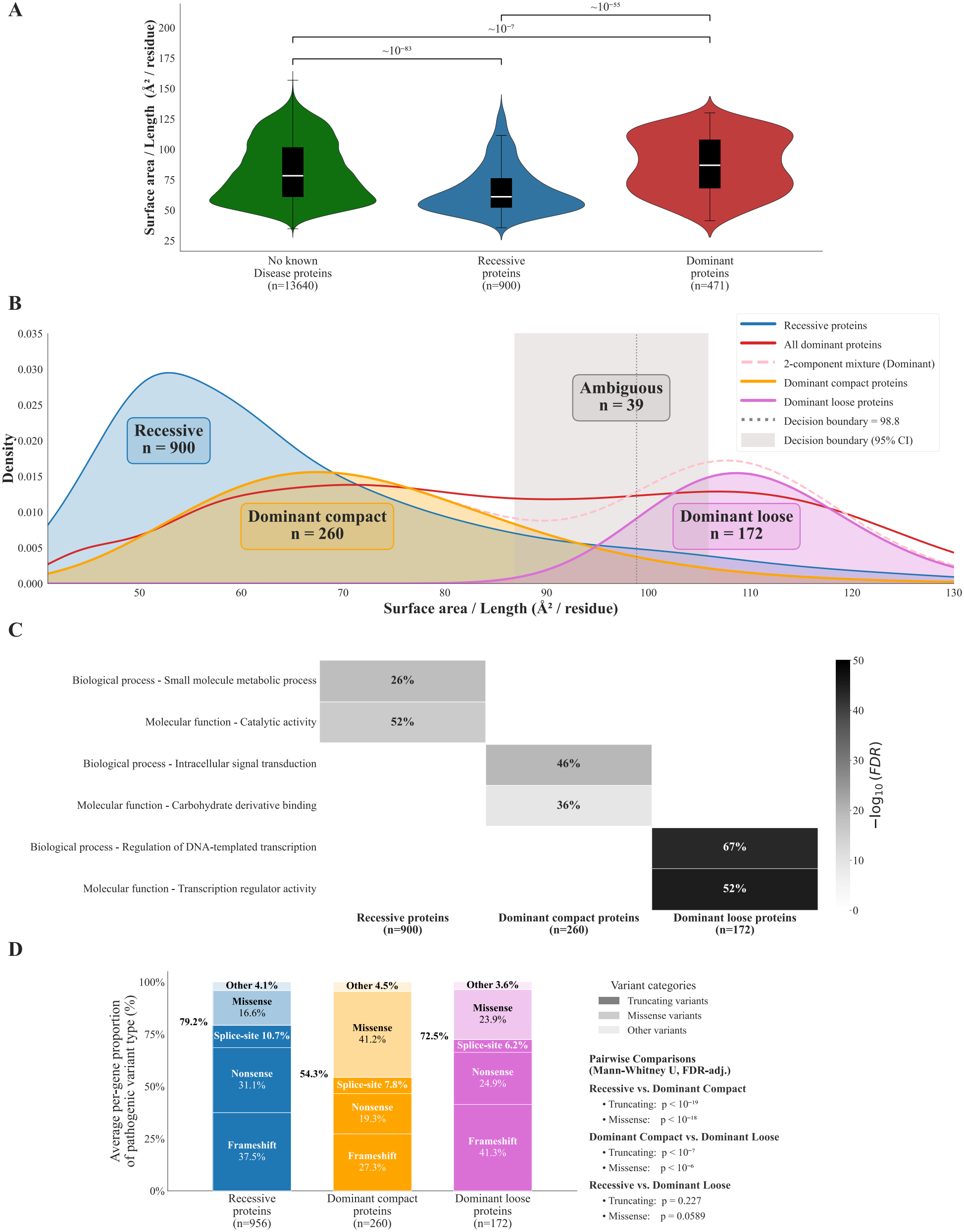
Dominant disease proteins partition into two subclasses with distinct structural, functional, and mutational profiles. **(A)** Solvent-accessible surface area normalized by peptide length (Å²/residue) across proteins with no known disease association (green), autosomal recessive proteins (blue), and autosomal dominant proteins (red). Comparisons were performed using two-sided Mann-Whitney U tests, with p-values indicated above brackets. **(B)** Kernel density distributions of surface-area-to-length ratios (Å²/residue) for recessive (blue) and all dominant (solid red) proteins. A two-component Gaussian mixture model fitted to log-transformed dominant protein values (dashed pink curve) resolves dominant proteins into “dominant compact” (orange) and “dominant loose” (magenta) subclasses. The vertical dotted grey line marks the decision boundary (98.8 Å²/residue), with the shaded grey region indicating the 95% bootstrap confidence interval (86.8 to 105.9 Å²/residue) and the ambiguous protein set (posterior probability < 0.7). **(C)** Gene Ontology (GO) enrichment analysis of top non-redundant Biological Process (GO:BP) and Molecular Function (GO:MF) terms across recessive, dominant compact, and dominant loose proteins. Tile color represents statistical significance (-log₁₀ FDR), and bold values indicate the percentage of proteins in each group annotated with the corresponding term. **(D)** Average per-gene proportion of pathogenic ClinVar variant consequences across recessive, dominant compact, and dominant loose proteins. Stacked bars display the breakdown of truncating variants (frameshift, nonsense, and splice-site; dark shading, with total truncating percentage shown to the left of each bar), missense variants (medium shading), and other variant types (light shading). Pairwise statistical comparisons for total truncating and missense proportions were performed using two-sided Mann-Whitney U tests with Benjamini-Hochberg FDR adjustment.

Having defined the two structural subclasses of dominant proteins (Supplementary Table S2), we next characterized the biological processes and molecular functions associated with each of the three groups (Figure 3C; Supplementary Table S3). Dominant loose proteins consist predominantly of transcription factors (67% involved in the regulation of DNA-templated transcription process, *p*=5.27×10^−44^; 52% exhibiting transcription regulator activity, *p*=1.09×10^−45^), whereas dominant compact proteins are enriched in signaling components (46% in intracellular signal transduction, *p*=1.92×10^−20^; 36% in carbohydrate derivative binding, *p*=1.03×10^−9^). Recessive proteins, by contrast, are primarily enzymatic (52% exhibiting catalytic activity, *p*=2.34×10^−16^) and they are enriched for small-molecule metabolic processes (26%, *p*=2.62×10^−19^), consistent with the fact that metabolic diseases are overwhelmingly recessive^22,53^.

Despite their structural and functional divergence, both dominant compact and dominant loose subclasses share similar dominant DRS distributions (Supplementary Figure S3A) and human population-level constraints, showing comparable intolerance to loss-of-function variants, and to gene copy gain and loss (Supplementary Figure S3B-D). Evaluation of subcellular localization and regulatory features across the separated subclasses confirmed that both dominant groups exceed recessive genes across regulatory hallmarks, while dominant loose proteins are predominantly nuclear and generally more tightly regulated than dominant compact genes (Supplementary Figure S4).

Examining the distribution of pathogenic variant types revealed that disease in both recessive and dominant loose genes is overwhelmingly driven by protein-truncating variants (averaging 79.2% and 72.5% per gene, respectively; Figure 3D). Conversely, dominant compact proteins exhibit a marked shift toward pathogenic missense variants (41.2%), significantly exceeding both recessive (16.6%, *p*<10⁻¹⁸) and dominant loose (23.9%, p<10⁻⁶) groups, alongside a corresponding reduction in truncating alleles (54.3%). We reasoned that truncations would culminate in (either dominant or recessive) loss-of-function, while other mechanisms, such as gain-of-function (typically dominant) – if existing – would result from missense mutations^4^. This notion suggests that, like recessive genes, dominant loose genes operate primarily via loss-of-function due to their common truncation mutations, while the missense-enriched dominant compact group emerges as the primary candidate for gain-of-function and dominant-negative pathogenicity.

### High baseline free energy overwhelms the destabilizing effect of structured-core missense variants in dominant loose proteins

Although truncating alleles predominate in dominant loose proteins (72.5%), missense variants still account for 23.9% of their pathogenic spectrum (Figure 3D). Given the intrinsic disorder of these proteins (Figure 3B), we mapped their missense mutations onto AlphaFold structures to assess their structural spread. This analysis revealed that, despite having extensive intrinsically disordered regions, pathogenic missense variants in dominant loose proteins avoid these regions^59^, which are less conserved and are associated with liquid-liquid-phase-separation^60^, and instead cluster tightly within the remaining well-folded functional cores^61^ (Figure 4A).

**Figure 4.**
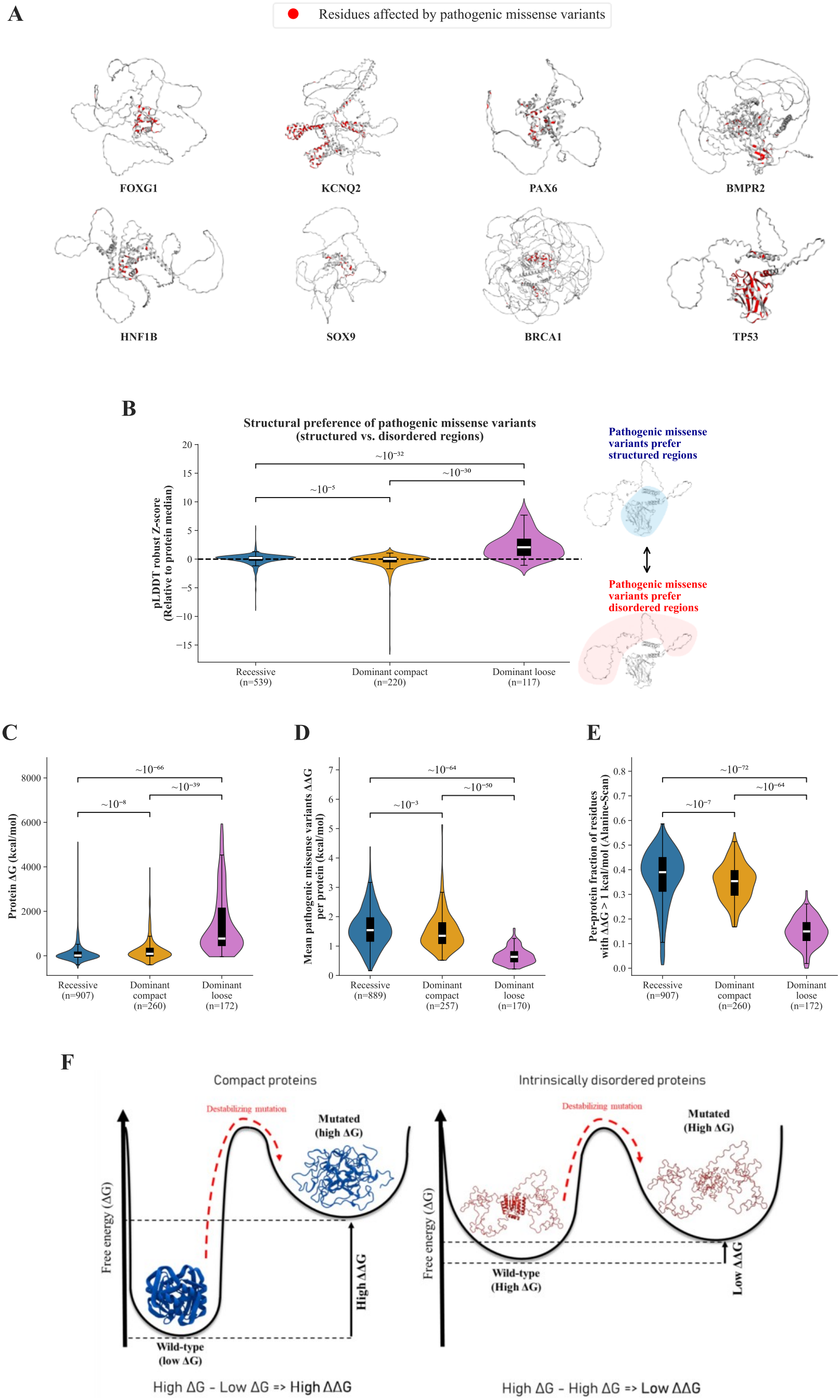
High baseline free energy overwhelms the destabilizing impact of structured-core missense variants in dominant loose proteins. **(A)** AlphaFold-predicted structures of representative proteins from the analyzed dataset. Red residues mark the positions of pathogenic missense variants mapped onto the protein structures. The shown proteins belong to the “Dominant loose” class, except for TP53, which is “Dominant compact”. Structured domains are rendered as compact globular regions with secondary structures, while intrinsically disordered regions appear as extended, unstructured loops. **(B)** Structural preference of pathogenic missense variants across recessive (blue), dominant compact (orange), and dominant loose (magenta) proteins, quantified as the per-protein robust Z-score of AlphaFold per-residue confidence scores (pLDDT) at mutated residues relative to each protein’s median pLDDT. Positive values indicate preferential localization within structured domains (shaded blue on the right schematic, illustrated using TP53), whereas negative values indicate localization within disordered regions (shaded pink). Comparisons were performed using two-sided Mann-Whitney U tests, with Benjamini-Hochberg-adjusted p-values indicated above brackets. **(C)** Baseline folding free energy (ΔG, kcal/mol) of wild-type proteins across the three inheritance groups. Statistical comparisons and boxplots are shown as in (B). **(D)** Mean predicted free-energy change (ΔΔG, kcal/mol) of known pathogenic missense variants per protein across the three groups. Statistical comparisons and boxplots are shown as in (B). **(E)** Mutational destabilization propensity, defined as the per-protein fraction of residues with a predicted ΔΔG > 1 kcal/mol following in silico residue-level alanine scanning across the entire protein sequence. **(F)** Schematic model illustrating the thermodynamic illusion in intrinsically disordered proteins. In compact proteins (left), the wild-type state resides in a deep thermodynamic energy well (low ΔG), so a destabilizing mutation causes a large free-energy shift (High ΔG mutated - Low ΔG wild-type = High ΔΔG). In intrinsically disordered and dominant loose proteins (right), the wild-type protein already resides at a high baseline free energy (high ΔG), compressing the net free-energy difference upon local domain disruption (High ΔG mutated - High ΔG wild-type = Low ΔΔG).

To systematically quantify this spatial preference across the three groups (recessive, dominant compact, and dominant loose), we calculated per-protein robust Z-scores (a modified version of the standard Z-score designed to resist outliers and extreme values) for AlphaFold per-residue confidence scores, pLDDT. This predicted Local Distance Difference Test is a well-established proxy for local structural order, in which a high value for an amino acid residue (pLDDT>70) signifies that it resides within a rigid, predictable structure, while a value<50 indicates that it resides in a disordered region. We assessed extent of local protein structure of residues affected by pathogenic missense variants, relative to each protein’s median pLDDT (Figure 4B). In recessive and dominant compact proteins, residues affected by pathogenic missense variants exhibit pLDDT robust Z-scores centered near zero, indicating that pathogenic variants residing in these proteins are roughly as structured as their harboring proteins. By contrast, pathogenic missense variants in dominant loose proteins are strongly shifted toward their (relatively rare) structured regions (Mann-Whitney U-test, *p*∼10⁻³² vs. recessive and *p*∼10⁻³⁰ vs. dominant compact; Figure 4B). Thus, when missense variants do cause disease in dominant loose proteins, they concentrate in, and thus may disrupt, their structured globular domains rather than their disordered regions.

This selective targeting of folded cores raised a fundamental question: how do pathogenic missense variants in dominant loose proteins affect their thermodynamic stability? Comparing the baseline folding free energy (ΔG) of wild-type proteins across the three groups revealed that dominant loose proteins reside at a vastly higher baseline free energy (lower intrinsic global stability; mean 1,437.96 kcal/mol) than both recessive (mean 153.50 kcal/mol; adjusted Mann-Whitney U-test p-value *p*<10⁻^66^) and dominant compact (mean 268.92 kcal/mol, *p*<10⁻^39^) proteins (Figure 4C). When evaluating the mean predicted free-energy change (ΔΔG) of known pathogenic missense variants per protein, variants in dominant loose proteins exhibit significantly lower apparent ΔΔG values than those in recessive (mean 1.60 kcal/mol, *p*<10⁻^64^) and dominant compact (mean 1.51 kcal/mol, *p*<10⁻^50^) proteins (Figure 4D). To assess overall structural stability, we performed residue-level alanine-scanning on all positions within each protein (Figure 4E). The fraction of positions with a predicted destabilizing effect (ΔΔG>1 kcal mol⁻¹) was significantly higher in recessive and dominant compact proteins, indicating greater structural fragility to single-residue substitutions than dominant loose proteins. To ensure these results were not specific to the Alanine-scan methodology, we evaluated the destabilization propensity using missense variants available through a single-nucleotide changes and observed a highly consistent fragility trend across the protein groups (Supplementary Figure S5). Consistent with their structural profiles (Figure 3B), compact proteins - both autosomal recessive and dominant compact - exhibit high structural fragility, whereas the less compact dominant loose proteins show substantially lower apparent fragility.

We propose that this situation reflects a thermodynamic overwhelming effect driven by difference in baseline stability (Figure 4F). The wild-type form of compact proteins (dominant and recessive alike) resides in a low-energy state, so destabilizing mutations yield large net free-energy shifts (high positive ΔΔG). Conversely, wild-type forms of dominant loose proteins already exist at a high ΔG due to their extensive disordered regions (Figure 4C). Consequently, severe disruption of a local folded core merely transitions the protein between two high free-energy states, minimizing the net free energy change (low ΔΔG). This high intrinsic free energy of the dominant loose proteins creates a computational illusion of mutational tolerance (reflected in low global ΔΔG values), rather than mutational stability^4,13^. Because dominant loose proteins are predominantly transcription factors, this computational illusion likely masks loss-of-function effects caused by the missense-induced destabilization of their structured core DNA-binding domains^62^, a shared loss-of-function mechanism consistent with the predominance of disease-causing truncation mutations in these proteins (Figure 3D).

### Dominant compact genes bifurcate further into two subclasses with distinct disease mechanisms and evolutionary origins

To understand why dominant compact genes exhibit an elevated average proportion of pathogenic missense variants (41.2%; Figure 3D), we analyzed variant type (i.e. missense vs truncation) distributions across individual dominant compact genes (Figure 5A). The distribution shows strong bimodality - disease in some dominant compact genes is driven almost entirely by missense mutations, whereas in other such proteins disease is predominantly driven by truncating mutations. Gaussian mixture modeling resolved two distinct clusters: a “truncation-skewed” gene group (*n*=162; mean missense 14.5%) and a “missense-skewed” group (*n*=82; mean missense 84.3%), separated by a narrow ambiguous zone (*n*=16 proteins). These successive classifications partition Mendelian disease genes into four terminal branches (compared in Figures 5B and 5D): starting with the initial split of (i) recessive vs dominant genes, partitioning dominant genes into (ii) dominant loose and dominant compact, with the latter ultimately bifurcating into (iii) truncation-skewed and (iv) missense-skewed subclasses.

**Figure 5.**
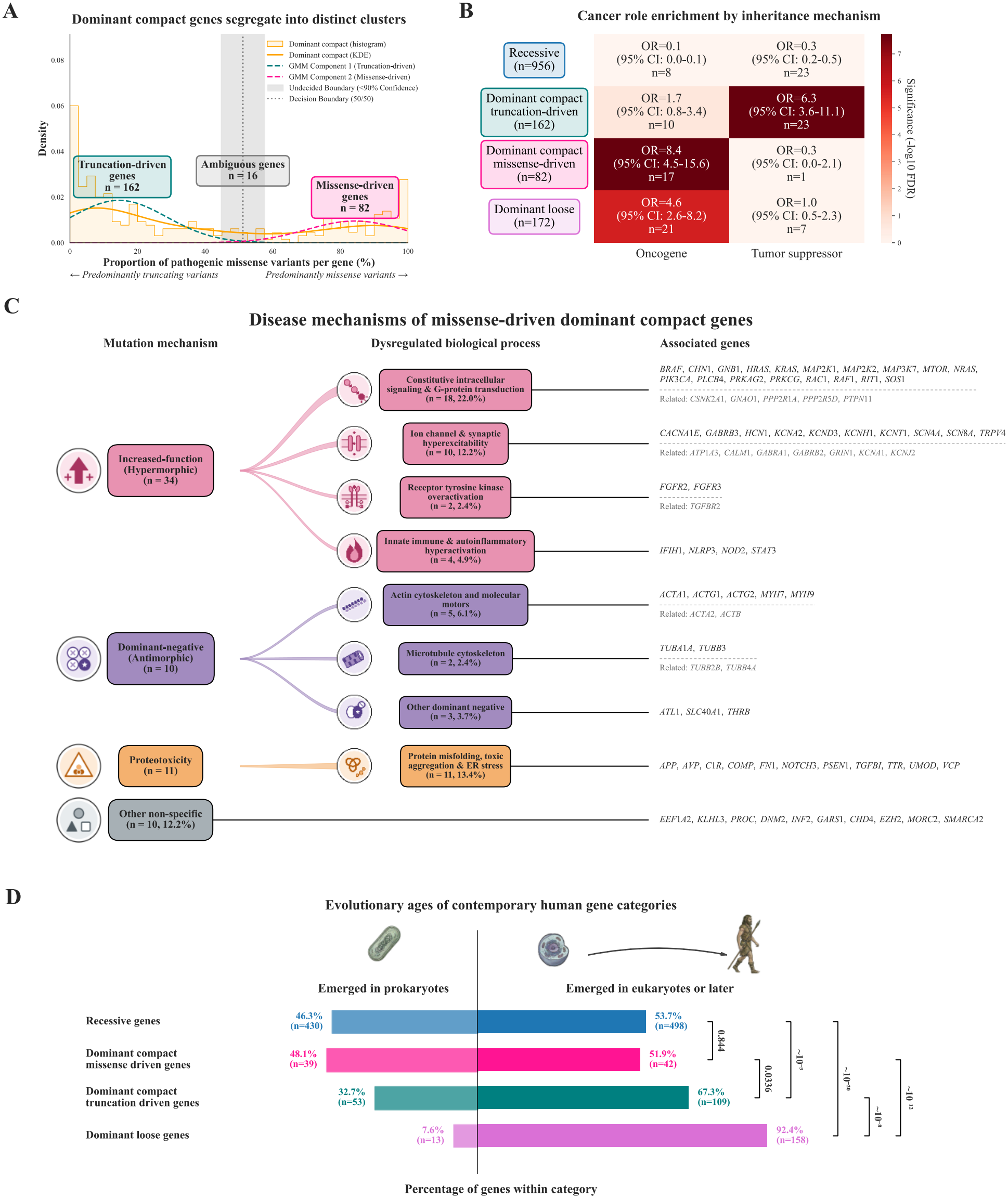
Dominant compact genes bifurcate into two subclasses with distinct disease mechanisms and evolutionary origins. **(A)** Distribution of the proportion of pathogenic and likely pathogenic ClinVar missense variants per gene across dominant compact genes. **(B)** Enrichment of gene categories for COSMIC Cancer Gene Census roles (oncogenes vs. germline tumor suppressors). Color intensity represents statistical significance (-log_10_FDR adjust p-value, Fisher’s exact test). **(C)** Manual curation of molecular disease mechanisms for all missense-skewed dominant compact genes based on OMIM. Associated genes explicitly annotated with the mechanism in OMIM are listed in black italics; functionally related genes in the same subclass with other or unverified missense mechanisms are listed below in smaller gray italics. **(D)** Phylostratigraphic evolutionary age distributions across gene categories, partitioned into genes that emerged in prokaryotes versus those that emerged in eukaryotes or later (Supplementary Table S5). Brackets on the right indicate Benjamini-Hochberg FDR-adjusted *p*-values from pairwise Chi-square tests.

Crucially, these “truncation-skewed” and “missense-skewed” labels might reflect clinical observation bias in our databases rather than a differential tolerance to loss-of-function mutations in nature. Indeed, in the general human population (gnomAD), missense-skewed dominant compact genes are just as intolerant to loss-of-function variants as truncation-skewed dominant compact genes (LOEUF Mann–Whitney U test, p=0.0735; Cohen’s d=-0.067) and far more constrained than recessive genes (p∼10^−30^; Supplementary Figure S6A), while showing comparable constraint to dominant loose genes (p=0.0528; Cohen’s d=0.119). The clinical scarcity of truncating alleles, despite severe population constraint, indicates a prenatal survivorship bias where germline loss-of-function is incompatible with embryonic survival. Thus, both truncation-skewed and missense-skewed subclasses are overwhelmingly haploinsufficient.

To test if the missense-skewed group is indeed associated with disease mechanisms other than loss-of-function, we cross-referenced the two dominant compact subclasses against the COSMIC Cancer Gene Census, revealing an opposing enrichment for tumor suppressors and oncogenes (Figure 5B). Truncation-skewed dominant compact genes are strongly and significantly enriched for tumor suppressors (consistent with a loss-of-function mechanism; OR=6.3, 95% CI: 3.6-11.1, *n*=23) but not for oncogenes, whereas missense-skewed dominant compact genes are depleted of tumor suppressors (OR=0.3, 95% CI: 0.0-2.1, *n*=1) and strongly and significantly enriched for oncogenes (consistent with a gain-of-function mechanism; OR=8.4, 95% CI: 4.5-15.6, *n*=17).

Manually annotating the disease mechanisms of these 82 missense-skewed genes using OMIM revealed three major non-loss-of-function categories, giving rise to a further level of subclassification of these genes (Figure 5C; Supplementary Table S4). The largest group comprises hypermorphic (increased-function) mutations (*n*=34) driving constitutive intracellular signaling (e.g., *BRAF*, *KRAS*, *PIK3CA*), ion channel and synaptic hyperexcitability, receptor tyrosine kinase overactivation, or innate immune hyperactivation. The second category consists of antimorphic (dominant-negative) mutations (*n*=10) that poison multimeric assemblies, such as the actin and microtubule cytoskeletons (e.g., *ACTA1*, *TUBA1A*). The third category encompasses proteotoxicity (*n*=11), characterized by misfolding and toxic aggregation (e.g., *APP*, *PSEN1*). Importantly, several unannotated genes share functional roles with these groups, suggesting analogous non-loss-of-function mechanisms. These include potential gain-of-function variants driving constitutive signaling (*CSNK2A1*, *GNAO1*, *PPP2R1A*, *PPP2R5D*, *PTPN11*), synaptic hyperexcitability (*ATP1A3*, *CALM1*, *GABRA1*, *GABRB2*, *GRIN1*, *KCNA1*, *KCNJ2*), and receptor overactivation (*TGFBR2*), as well as potential dominant-negative variants disrupting cytoskeletal assemblies (*ACTA2*, *ACTB*, *TUBB2B*, *TUBB4A*).

We compared phylostratigraphic ages to determine if these mechanistic divisions reflect distinct evolutionary origins (Figure 5D; Supplementary Table S5). Recessive and missense-skewed dominant compact genes exhibit nearly identical evolutionary age distributions, with nearly half originating in prokaryotes (46.3% and 48.1%, respectively; Chi-square test *p*=0.845). Conversely, dominant loose genes are younger, i.e. overwhelmingly eukaryotic (92.4%), as expected from nuclear transcription factors. Truncation-skewed dominant compact genes occupy an intermediate position (67.3% eukaryotic; *p*∼10⁻³ vs. recessive, *p*∼10⁻⁸ vs. loose) and diverge only modestly from missense-skewed dominant compact genes (*p*=0.034). Evolutionarily, ancient recessive (metabolic) and missense-skewed (proto-oncogene) genes trace back to unicellular organisms that serve as positive regulators of cell division. In contrast, truncation-skewed tumor suppressors, negative regulators of cell division, evolved later, likely to counteract uncontrolled cell division in multicellular organisms. Lastly, dominant loose transcription factors emerged almost exclusively in eukaryotes.

Finally, a structural comparison of both dominant compact subclasses reveals modest structural and biophysical differences between them (Supplementary Figure S6): compared to truncation-skewed proteins, missense-skewed proteins have slightly higher mean pLDDT scores (*p*∼10^−3^, Cohen’s *d* = -0.40), lower surface-area-to-length ratios (*p*∼10^−2^, Cohen’s *d*=0.41), and lower mean pathogenic variant ΔΔG values per protein (*p*∼10^−3^,Cohen’s *d*=0.33), consistent with fold-preserving non-loss-of-function mechanisms^4^.

When applied to recessive and dominant loose genes, Gaussian mixture analysis showed no clear separation of recessive genes based on pathogenic missense enrichment (Supplementary Figure S7A). In contrast, it revealed a small subset of dominant loose genes (*n*=33, 19%) slightly enriched for missense over truncating variants (57.8%; Supplementary Figure S7B). Notably, this group includes seven keratin genes (*KRT1*, *KRT5*, *KRT6A*, *KRT9*, *KRT10*, *KRT16*, *KRT17*) associated with dominant-negative mechanisms^30^ despite tolerating loss-of-function mutations (median LOEUF = 0.87, IQR: 0.73–0.88; range: 0.54–1.18). Although based on a small sample, this suggests that by neutralizing protein products from both alleles, dominant-negative variants mimic biallelic inactivation and act functionally as a recessive mechanism.

### Protein structure and gene regulatory features enable accurate prediction of inheritance mode

To determine if biological properties alone can predict genes’ inheritance mode, we trained an XGBoost machine learning model blind to clinical variant data and established disease associations. We focus here on classification of dominant vs. recessive mode of inheritance. The model utilized 12 features (Supplementary Table S6) encompassing mutational and dosage constraints (loss-of-function intolerance, missense intolerance, haploinsufficiency, triplosensitivity), evolutionary and regulatory signals (miRNA target sites, conservation in CDS, 5’ and 3’ UTRs), and protein architecture (surface area-to-length ratio, complex membership, protein-protein interaction degree, phosphorylation sites; dataset provided in Supplementary Table S7).

Using fivefold cross-validation on genes with known Clinical Dominant-Recessive Scores (DRS), the classifier achieved a mean AUC of 0.93 (range: 0.91–0.95; Figure 6A). SHAP^63^ (SHapley Additive exPlanations) analysis (Supplementary Table S8) revealed that while loss-of-function intolerance (LOEUF; mean |SHAP|=0.785) and dosage sensitivity (pTriplo |SHAP|=0.457; pHaplo |SHAP|=0.412) were major determinants^10–12^, the strongest overall predictor, by a slight margin, was the purely protein structural surface-area-to-length ratio (mean |SHAP|=0.787; Figure 6B). To ensure performance wasn’t circularly driven by population constraint or dosage metrics, we trained an ablated model, excluding LOEUF, missense intolerance, pHaplo, and pTriplo (Supplementary Figure S8). Relying solely on the remaining structural, evolutionary, and regulatory features, this constraint-free model maintained robust discriminatory power (mean AUC=0.89), with surface-area-to-length ratio remaining the top predictor (mean |SHAP|=1.15).

**Figure 6.**
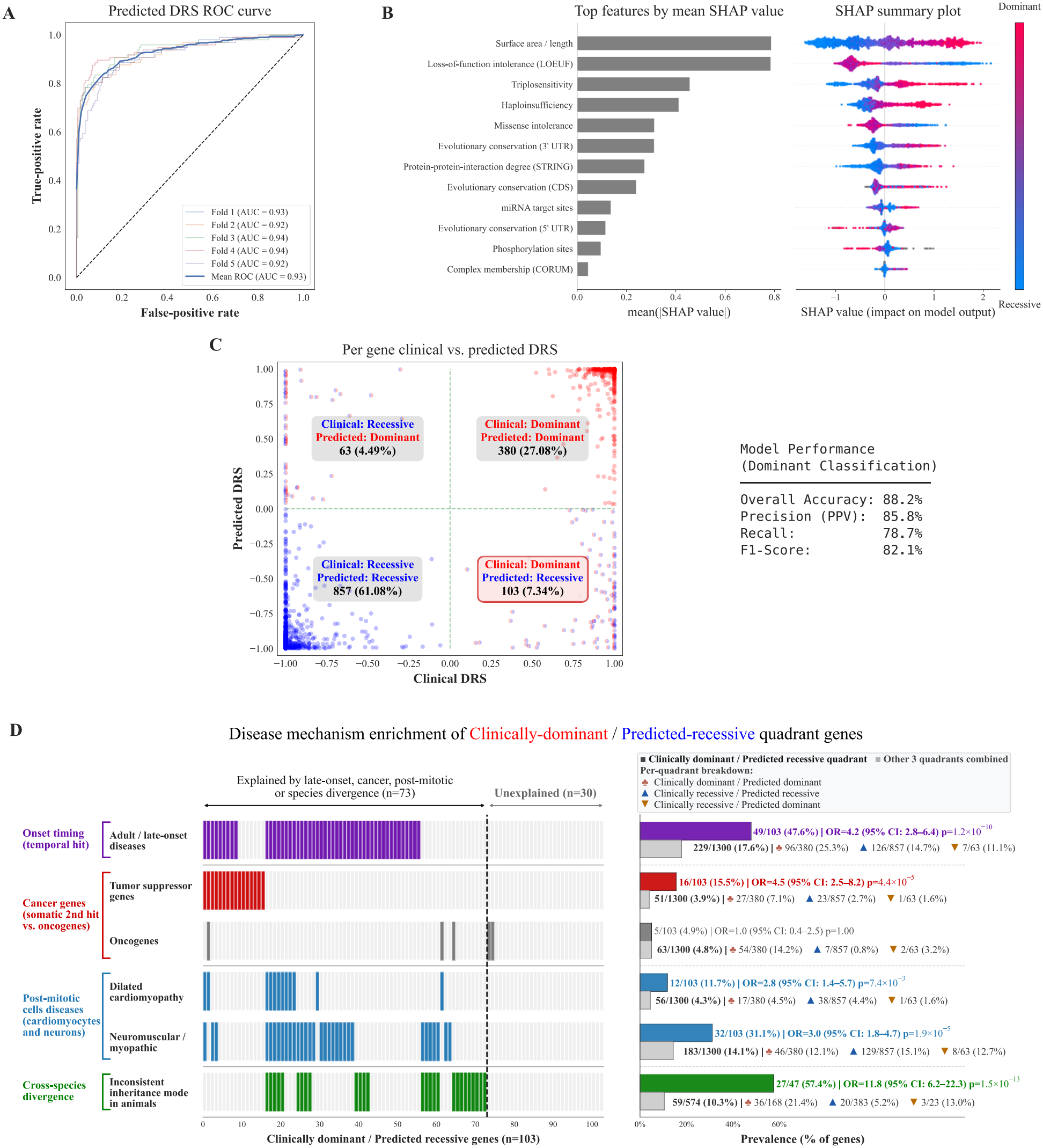
Accurate prediction of inheritance mode using structural features reveals divergence between clinical and biological paradigms of dominance. **(A)** Receiver operating characteristic (ROC) curves for fivefold stratified cross-validation of the XGBoost classifier trained on genes with known Clinical Dominant-Recessive Scores (DRS). **(B)** SHAP feature importance analysis. The bar plot (left) ranks features by their mean absolute SHAP value, representing overall contribution to the model. The beeswarm plot (right) illustrates the distribution, direction, and magnitude of each feature’s impact on the predicted DRS. Feature descriptions are provided in Supplementary Table S6. **(C)** Comparison between leave-one-out cross-validation (LOOCV) predicted DRS and Clinical DRS across individual genes. Genes are classified into four quadrants based on concordance between predicted and clinical inheritance tendencies (dominant vs. recessive). Model evaluation metrics for dominant classification are shown to the right. The discordant Clinically dominant / Predicted recessive quadrant, which is the focus of panel D, is highlighted in red. **(D)** Disease mechanism enrichment of the 103 Clinically dominant / Predicted recessive quadrant genes (Supplementary Table S11). Left: OncoPrint matrix displaying gene-level annotations across six tracks spanning four biological categories: onset timing (adult/late-onset diseases), cancer roles (germline tumor suppressor genes vs. oncogenes), post-mitotic cell diseases (dilated cardiomyopathy and neuromuscular/myopathic disorders), and cross-species divergence (inconsistent inheritance mode across mammalian animal models). The vertical dashed line separates genes explained by at least one mechanism from unexplained genes. Right: Prevalence of each category among Clinically dominant / Predicted recessive genes (colored bars) compared to the other three quadrants combined (gray bars), with individual breakdowns for the remaining three quadrants. Odds ratios (OR), 95% confidence intervals (CI), and p-values were calculated using one-sided Fisher’s exact tests.

Applying the model across the 1,403 genes included in the analysis (Using leave one out cross validation for genes with a known DRS; per-gene SHAP scores and predictions are provided in Supplementary Tables S9 and S10, respectively), the model predicted ∼27% as dominant (DRS>0) and ∼73% as recessive (DRS<0). For 1,403 high-confidence labeled genes, predictions achieved 88.2% accuracy, 85.8% precision and 78.7% recall (Figure 6C). Concordance was high (61.08% recessive, 27.08% dominant), while the 166 discordant genes (11.83%) were asymmetric: the model was 1.6-fold more likely to predict a clinically dominant gene as recessive (7.34%) than to predict dominance for clinically annotated recessive genes (4.49%). Reflecting their structural similarity to recessive proteins, dominant compact proteins were 2.65-fold more likely to be misclassified as recessive (68 of 260) than dominant loose proteins (17 of 172; *p*=2.24×10⁻^5^). We ran DRS prediction for the rest of the 13,581 genes that are not known to be disease associated. The model predicted 2,522 dominant genes (DRS≥0.5), 9,022 recessive ones (DRS≤-0.5), and the rest 2,037 genes remain unclassified (Supplementary Table S10). While these predictions reflect intrinsic dominant- and recessive-like architectures rather than monogenic disease association, we raise the possibility that genes without Mendelian phenotypes may still contribute to complex traits in a dominant- or recessive-like manner, with potential relevance for polygenic risk scores (PRS) and oligogenic disorders.

### Genetic and environmental second-hits explain proteins with discordant annotation and prediction

We next investigated the 103 discordant genes in the right bottom quadrant in Figure 6C that are clinically annotated as dominant yet predicted to be recessive based on their biological features (Clinical DRS > 0, predicted DRS < 0), to identify potential causes for this discordance (Figure 6D; Supplementary Table S11). We reasoned that such cases may result from a second somatic hit, such that a germ-line heterozygote individual for a truly recessive variant develops the disease when the normal allele gets mutated somatically. This notion makes several testable predictions. The first is that it predicts a late age of onset of these diseases. Indeed, we observe among the annotated dominant – yet predicted recessive genes a striking enrichment for adult- and late-onset diseases, encompassing nearly half of the genes (49/103, 47.6% vs. 229/1,300, in contrast to only 17.6% such late-onset in genes belonging to the other three quadrants; OR=4.2, 95% CI: 2.8–6.4, *p*=1.2×10⁻^10^).

A prominent component of this late-onset group is tumor suppressor genes, which are strongly enriched in the right bottom quadrant (16/103, 15.5% vs. 51/1,300, 3.9% in the other three quadrants; OR=4.5, 95% CI: 2.5–8.2, *p*=4.4×10⁻^5^). Mechanistically, tumor suppressor genes in this category, such as *BRCA1, BARD1, BRIP1, CDKN2A, MSH2*, and *MSH6,* follow Knudson’s “two-hit” model^64^: although heterozygous carriers are clinically classified as dominant due to elevated lifetime cancer risk, tumorigenesis requires biallelic inactivation. Our model accurately captures this cellular-level biological recessiveness. Supporting this notion, oncogenes, which require only a single gain-of-function allele, showed no enrichment in this discordant quadrant (OR=1.0, *p*=1.00) and were instead strongly enriched in the concordant dominant quadrant (Figure 6C upper right; 54/380, 14.2% vs. 0.8% in concordant recessive).

Interestingly, other genes in this quadrant, some of which are neither classical tumor suppressors nor associated with malignant diseases, are already established as acting via a Knudson two-hit mechanism, including *ARMC5* in macronodular adrenal hyperplasia^65^, *AIP* in pituitary adenomas^66^, *CCM2* in cerebral cavernous malformations^67^, and *GLMN* in cutaneous venous malformations^68^. Furthermore, a somatic second-hit model has been proposed for other genes in this cohort, such as *PRKCSH* in polycystic liver disease^69^, *NPRL3* in epilepsy^70^, *ACVRL1*^71^ in telangiectasia, *TMEM127* in pheochromocytoma^72^, and *UMOD* in polycystic kidney disease^73^.

A second late-onset group involves post-mitotic cell pathologies, specifically dilated cardiomyopathy (12/103, 11.7% vs. 56/1,300, 4.3%; OR=2.8, 95% CI: 1.4–5.7, *p*=7.4×10⁻^3^) and neuromuscular/myopathic disorders (32/103, 31.1% vs. 183/1,300, 14.1%; OR=3.0, 95% CI: 1.8–4.7, *p*=1.9×10⁻^5^). Because terminally differentiated cells like cardiomyocytes and neurons do not divide, a single-cell somatic mutation cannot clonally expand to cause organ-wide disease via a Knudson-style second hit. Instead, the “second hit” in these tissues is likely physiological or environmental -such as cumulative mechanical stress^74,75^, hemodynamic and hormonal overload during pregnancy, cardiotoxic exposures including alcohol and anthracyclines^74,76^, and cumulative proteotoxic or oxidative damage over a lifetime^77^.

Thus, across both dividing and non-dividing tissues, these clinically dominant disorders share an underlying recessive-like biology in which a single inherited germline allele is insufficient to cause a disease on its own and requires a secondary somatic hit, either genetic or environmental, to manifest clinically. They are clinically labeled as dominant because they require medical attention, but not because they cause an immediate biological pathogenicity in true heterozygotes^78,79^.

We have shown earlier that gene tendency towards recessive and dominant diseases is concordant between mammals (Figure 1E). Among the 47 discordant genes with mammalian models evaluated in our current analysis (any two animal species, not necessarily including humans), 57.4% (27/47) exhibit discordant inheritance modes across species, compared to just 10.3% (59/574) in other quadrants (OR=11.8, 95% CI: 6.2–22.3, *p*=1.5×10⁻^13^; Figure 6D). This discrepancy likely reflects an experimental and physiological ascertainment bias rather than true evolutionary divergence. Whereas humans live long enough to accumulate somatic or environmental “second hits” and thus present clinically as late-onset heterozygotes, shorter-lived animal models such as mice rarely do. Consequently, heterozygotes for late-onset variants remain understudied in these models, leading these disorders to be cataloged as recessive despite their dominant clinical presentation in humans.

Notably, the model predicted a recessive inheritance pattern for all seven keratin genes cited earlier as loss-of-function-tolerant, dominant-negative examples (*KRT1, KRT5, KRT6A, KRT9, KRT10, KRT16,* and *KRT17*), even though only two fall into the “explained” group. This suggests that the dominant-negative mechanism, by effectively knocking out the function of both alleles, behaves biologically like a recessive loss of function.

Taken together, late-onset timing, tumor suppression, post-mitotic tissue vulnerability, and cross-species inheritance divergence account for 73 of the 103 clinically dominant / predicted recessive genes, leaving 30 unexplained - a subset of which may reflect dominant-negative mechanisms.

## DISCUSSION

Although pathogenicity acts at the variant level, clinical genetics routinely labels entire genes as dominant or recessive^30^. Our results show this heuristic reflects an intrinsic biological reality rather than circular annotation: dominant genes are dosage-sensitive, tightly expression-regulated across DNA, RNA, and protein levels, and preserve their inheritance mode across mutation types (missense and truncation) and are consistent across laboratory mammalian animals (Figures 1,2). Structurally, they partition into disordered “dominant loose” proteins - where high baseline free energy overwhelms core missense destabilization, explaining prior reports of lower ΔΔG in dominant variants^4,13^ (Figure 4) - and folded “dominant compact” proteins that split into truncation-skewed and missense-skewed subclasses, both remaining loss-of-function intolerant (Figures 3,5; Supplementary Figure S6).

Perhaps the most revealing aspect of our study came from predicting a recessive architecture for clinically dominant genes, exposing a gap between clinical labels and cellular biology (Figure 6). Tumor suppressors such as *BRCA1* and *MSH2* are cellularly recessive, requiring a somatic genetic second hit under Knudson’s model^64^. Extending this logic to post-mitotic disorders - such as dilated cardiomyopathy and neuromuscular diseases, where somatic mutations cannot clonally expand - points to an environmental second hit of cumulative mechanical stress, proteotoxicity, or wear-and-tear acting on a heterozygous baseline. This also explains the 57.4% cross-species discordance: animal models might rarely live long enough to develop late-onset diseases.

Indeed, while clinicians define dominance and recessiveness by inheritance patterns and the need for medical attention, our model takes a strictly biological view: dominant genes evolved to require exactly two functional copies, whereas recessive genes require at least one, shifting the emphasis from zygosity to function. This distinction explains the disease mechanisms of each group. In dominant genes, any deviation from two functional alleles causes disease; even when a mutation alters protein function, pathology may stem less from the altered activity itself than from violating this two-copy requirement. Conversely, biologically recessive genes can cause disease via a single dominant-negative mutation that functionally disables both alleles, despite its heterozygous state and *dominant*-negative label. Likewise, because recessive genes tolerate extra copies (Figure 1C), activity-increasing mutations are buffered, explaining why “recessive gain-of-function” is a practically non-existent clinical term.

This shift from zygosity to function is emphasized by the fact that many contemporary Mendelian genes originated in haploid prokaryotes (Figure 5D), where dominance and recessiveness do not apply in terms of zygosity, yet remain central from a functional and regulatory standpoint. As life transitioned toward diploid multicellularity, the ancestral genes occupying critical network nodes demanded tailored regulation and dosage constraints to maintain cellular stability. Consequently, studying modern dominant disease genes provides a unique retrospective lens, illuminating the critical molecular bottlenecks that had to be overcome during the dawn of complex life.

Reframing dominance around functional dosage and protein architecture directly informs variant interpretation, mechanistic discovery, and experimental modeling. In diagnostics, genome-wide predicted DRS serves as a mechanistic prior: a heterozygous variant in a biologically dominant gene points to immediate dosage sensitivity, whereas one in a biologically recessive gene warrants searching for a missed genetic or environmental second hit or a dominant-negative effect^80^. Within dominant compact genes, compactness and variant profiles further separate truncation-skewed haploinsufficiency from missense-skewed hypermorphic, dominant-negative, or proteotoxic pathways, generating testable hypotheses even for uncharacterized genes (Figure 5C). Together, these classifications (Figure 7) guide cellular modeling in place of whole-organism studies. Biologically dominant genes should yield phenotypes upon heterozygous perturbation (with homozygous loss often lethal) or variant-specific knock-in for missense-skewed compact genes, whereas clinically dominant, biologically recessive genes will likely require biallelic knockout, knock-in of a dominant-negative variant, or applied stress to unmask phenotypes in vitro.

**Figure 7.**
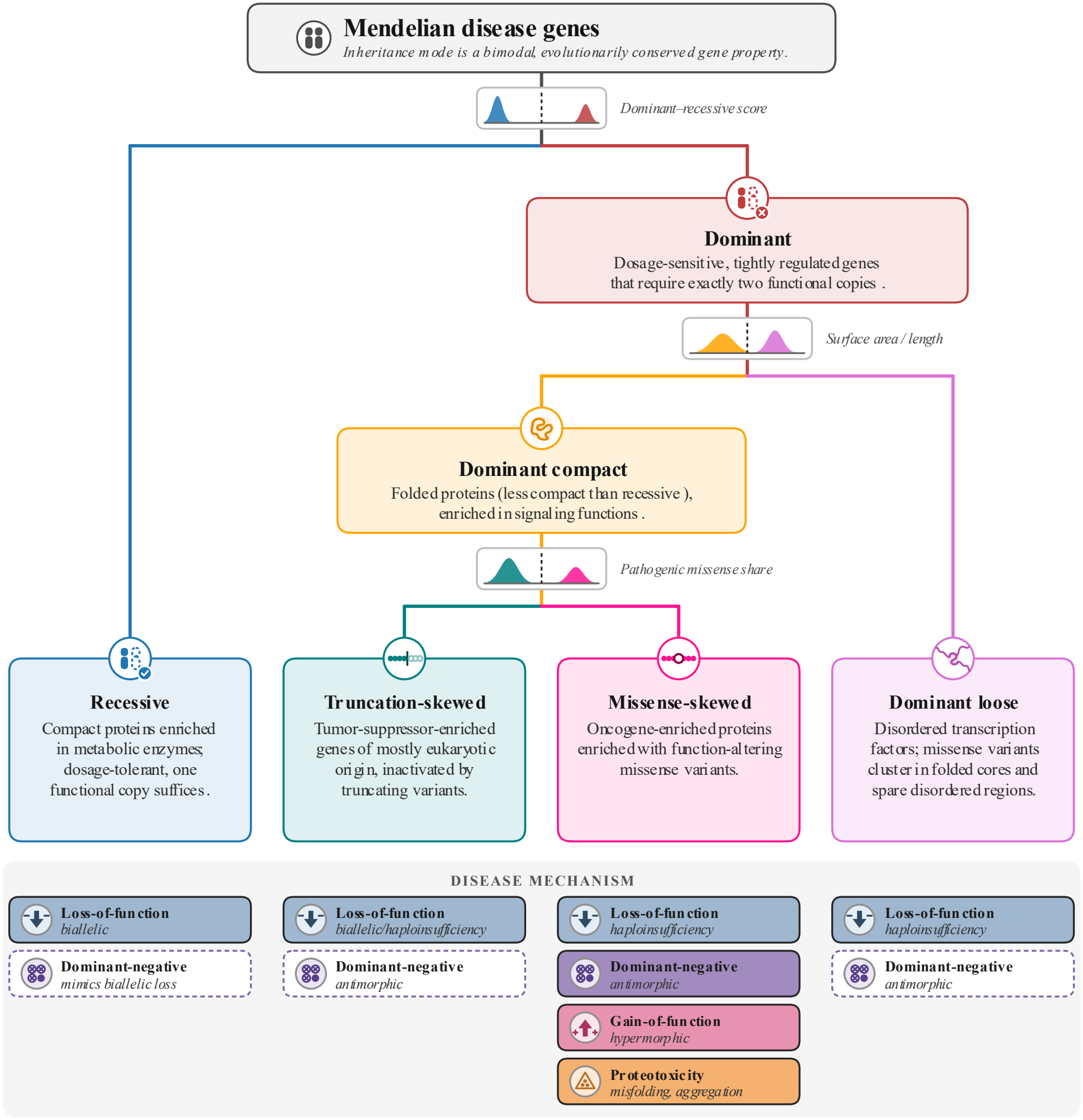
Hierarchical classification of Mendelian disease genes by inheritance mode, protein architecture, and disease mechanism. Sequential partitioning by Dominant–Recessive Score (DRS), protein surface-area-to-length ratio, and pathogenic missense share resolves autosomal disease genes into four terminal subclasses: recessive, dominant compact truncation-skewed, dominant compact missense-skewed, and dominant loose. The bottom panel maps molecular disease mechanisms onto each branch, distinguishing mechanisms characteristic of and concentrated in each subclass (solid boxes) from conditional, variant-specific dominant-negative effects that can still arise outside the missense-skewed group - such as mutations disrupting multimeric assemblies or mimicking biallelic loss in dosage-tolerant genes (dashed boxes).

This framework also carries implications for therapeutics and complex trait genetics. Biologically recessive genes, including clinically dominant second-hit disorders that tolerate extra copies, should be more forgiving targets for conventional gene replacement. By contrast, biologically dominant genes demand tightly controlled interventions, such as allele-specific silencing or base editing, to avoid overexpression toxicity. Beyond Mendelian disease, predicted DRS may refine polygenic risk scores (PRS) and assist in detection of oligogenic disorders, as weighting variants in architecturally dominant, network-central genes could better capture non-additive and epistatic contributions to complex traits.

In interpreting these findings, we must acknowledge two main limitations of our model. First, although training strictly on biological features minimizes ascertainment bias, the Clinical DRS labels used as ground truth remain rooted in clinical annotations. Consequently, the training set may still encompass additional divergences between clinical classification and cellular biology beyond the discordant cases identified here. Second, our structural analysis was restricted to monomeric AlphaFold structures. Given our observation that dominant proteins are significantly more likely to function within heteromeric complexes than recessive proteins, future studies must evaluate complex interfaces, as monomeric analyses may also mask dominant-negative effects in recessive proteins. Protein-protein interactions inevitably influence structural stability and mutational buffering, elements that isolated monomeric models cannot fully capture.

Ultimately, the profound architectural divergence between dominance and recessiveness highlights that Mendelian inheritance is not merely a pedigree phenomenon. Rather, dominant diseases are a tax an organism must pay for utilizing fragile, tightly regulated networks to achieve biological complexity.

## CODE AVAILABILITY

All custom code required to reproduce the analyses, results, and figures from the raw data will be archived and made publicly available on Zenodo upon peer-reviewed publication.

## ACKNOWLEDGMENTS

We acknowledge the Minerva Center for Live Emulation of Evolution in the lab of the Minerva Foundation for grant support. YP is a Ben May Professorial Chair and a Kimmel Investigator. NH was supported in part by a Foulkes Foundation Fellowship.

## SUPPLEMENTARY

**Supplementary Figure S1.**
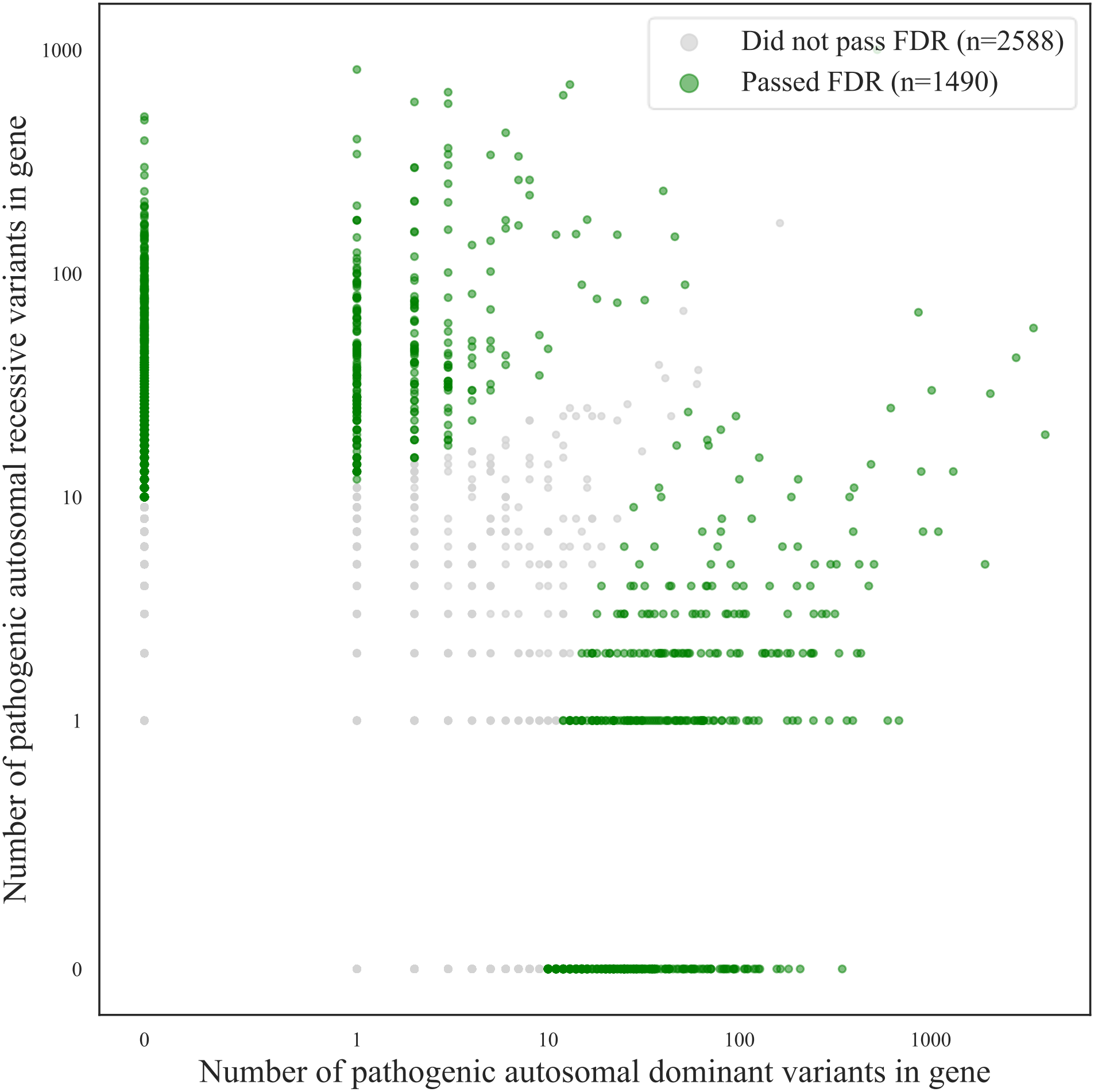
Insignificant inheritance bias is driven by low variant counts rather than mixed inheritance. Scatter plot displaying the number of pathogenic autosomal dominant variants versus the number of pathogenic autosomal recessive variants for each analyzed gene (pseudo-logarithmic scale). Genes exhibiting a statistically significant inheritance bias (FDR-adjusted p < 0.01) are highlighted in green, while genes that failed to reach statistical significance are shown in grey.

**Supplementary Figure S2.**
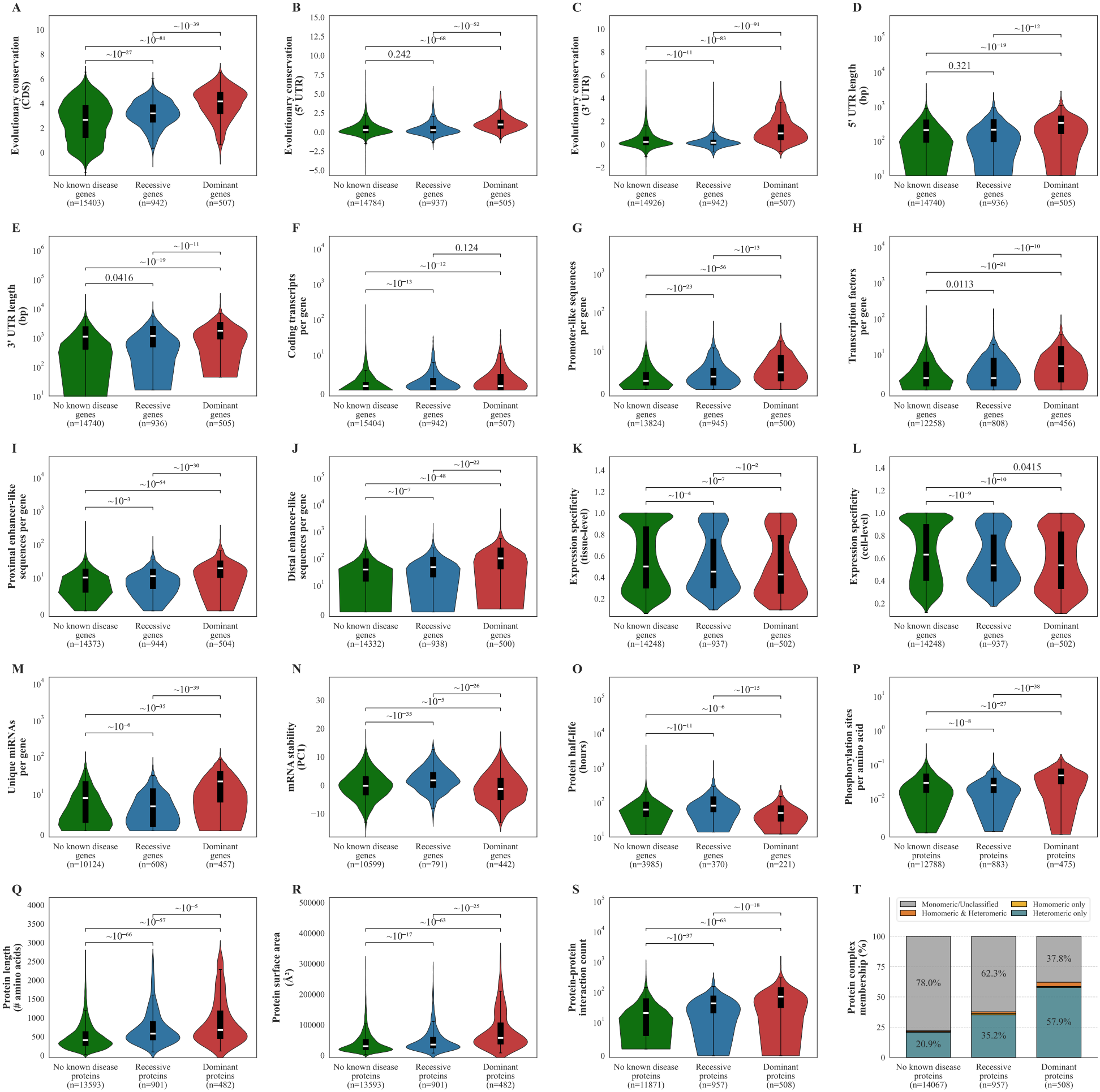
Dominant disease-associated genes are more tightly regulated across genomic, transcriptomic, and proteomic levels than recessive genes. Comparison of genes that are predominantly recessive (blue), predominantly dominant (red) and no-known-disease associated (green). **(A)** Mean phyloP evolutionary constraint scores (100-vertebrate alignment) across coding DNA sequence (CDS). **(B-C)** Mean phyloP evolutionary constraint scores across 5’ and 3’ untranslated regions (UTRs; 100-vertebrate alignment). **(D-E)** Comparison of 5’ and 3’ untranslated region (UTR) lengths (in base pairs, log scale). **(F)** Number of coding transcripts per gene. **(G-J)** Number of ENCODE regulatory elements per gene, grouped by regulatory element type. **(K-L)** Expression specificity (Tau) at the tissue and cell levels. **(M)** Number of distinct microRNAs predicted to target each gene, based on TargetScan annotations. **(N)** Transcript stability estimated using the consensus mRNA half-life principal component (*Agarwal & Kelley, 2022*). **(O)** Protein half-lives were estimated from high-quality SILAC-based measurements, averaged across replicates (*Mathieson et al., 2018*). **(P)** Distribution of phosphorylation sites per amino acid across inheritance groups (dbPTM data normalized by AlphaFold protein length). **(Q-R)** Global structural properties from AlphaFold models. **(S)** Number of high-confidence (STRING score ≥ 700) protein–protein interaction partners per protein. **(T)** Distribution of human proteins across heteromeric, homomeric, or monomeric/unclassified complex membership categories, based on CORUM human complex annotations. All comparisons were performed using two-sided Mann-Whitney U tests. Benjamini-Hochberg-adjusted p-values are indicated above brackets.

**Supplementary Figure S3.**
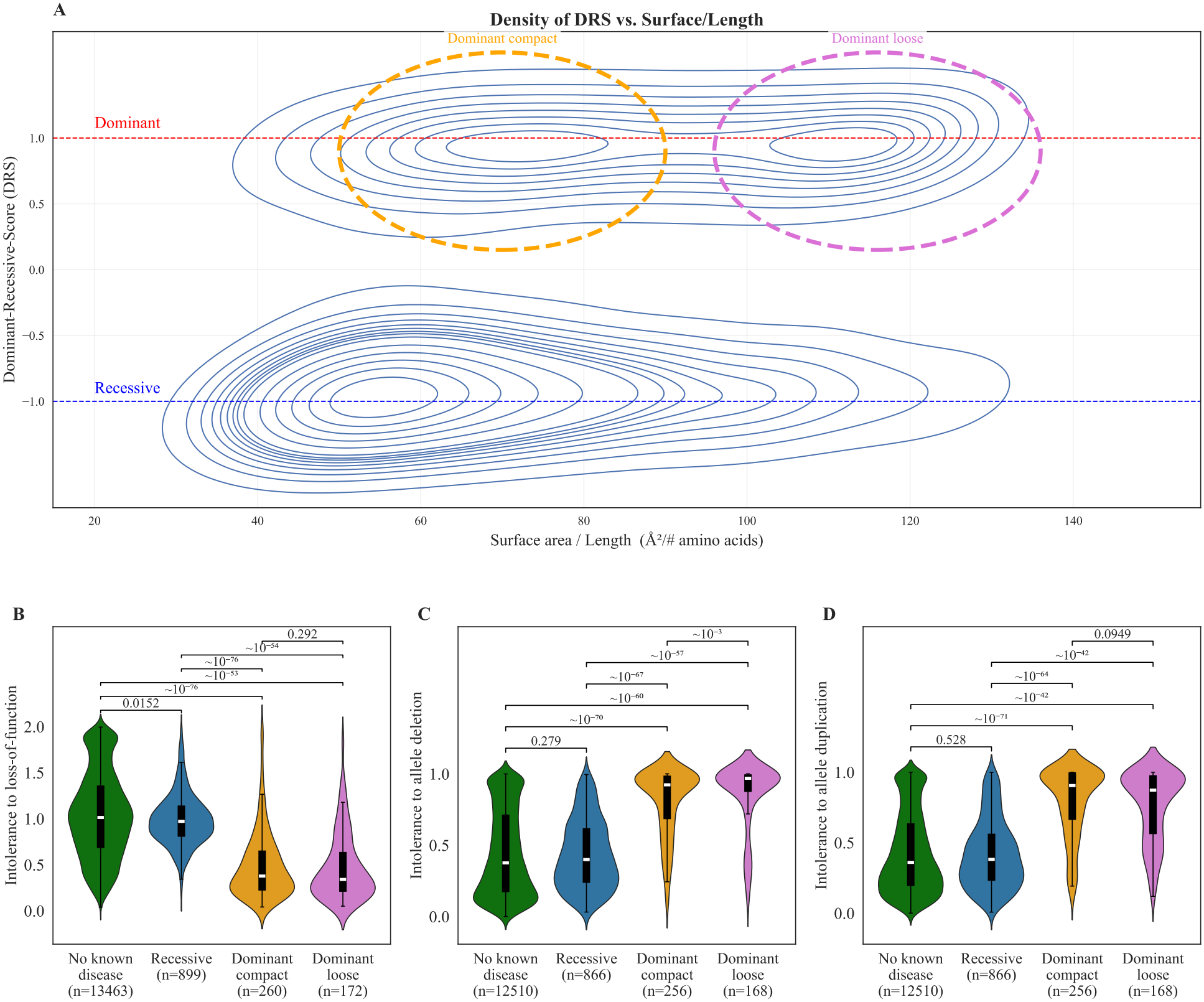
Dominant compact and dominant loose genes are similarly intolerant to loss-of-function, allele-deletion and allele-duplication events. Comparison of genes that are predominantly recessive (blue), dominant compact (orange), dominant loose (magenta) and no-known-disease associated (green). **(A)** Density plot of Dominant–Recessive Score (DRS; higher values = dominant, lower values = recessive) versus protein compactness (surface area/ peptide length) among 1423 proteins with DRS and structural data, showing that dominant compact and dominant loose proteins differ in structural properties but share comparable DRS values. **(B)** Loss-of-function (LoF) intolerance scores (LOEUF), representing the ratio of observed to expected LoF mutations from the gnomAD database. Values range from 0 (highly intolerant to LoF variants) to 1 (tolerant) to 2 (observed LoF variant count exceeds expectation). **(C-D)** Dosage sensitivity scores (*Collins et al. 2022*) for allele deletion (pHaplo) and duplication (pTriplo). Values range from 0 (tolerant to allele deletion/duplication) to 1 (highly intolerant to allele deletion/duplication). All comparisons were performed using two-sided Mann-Whitney U tests. Benjamini-Hochberg-adjusted p-values are indicated above brackets.

**Supplementary Figure S4.**
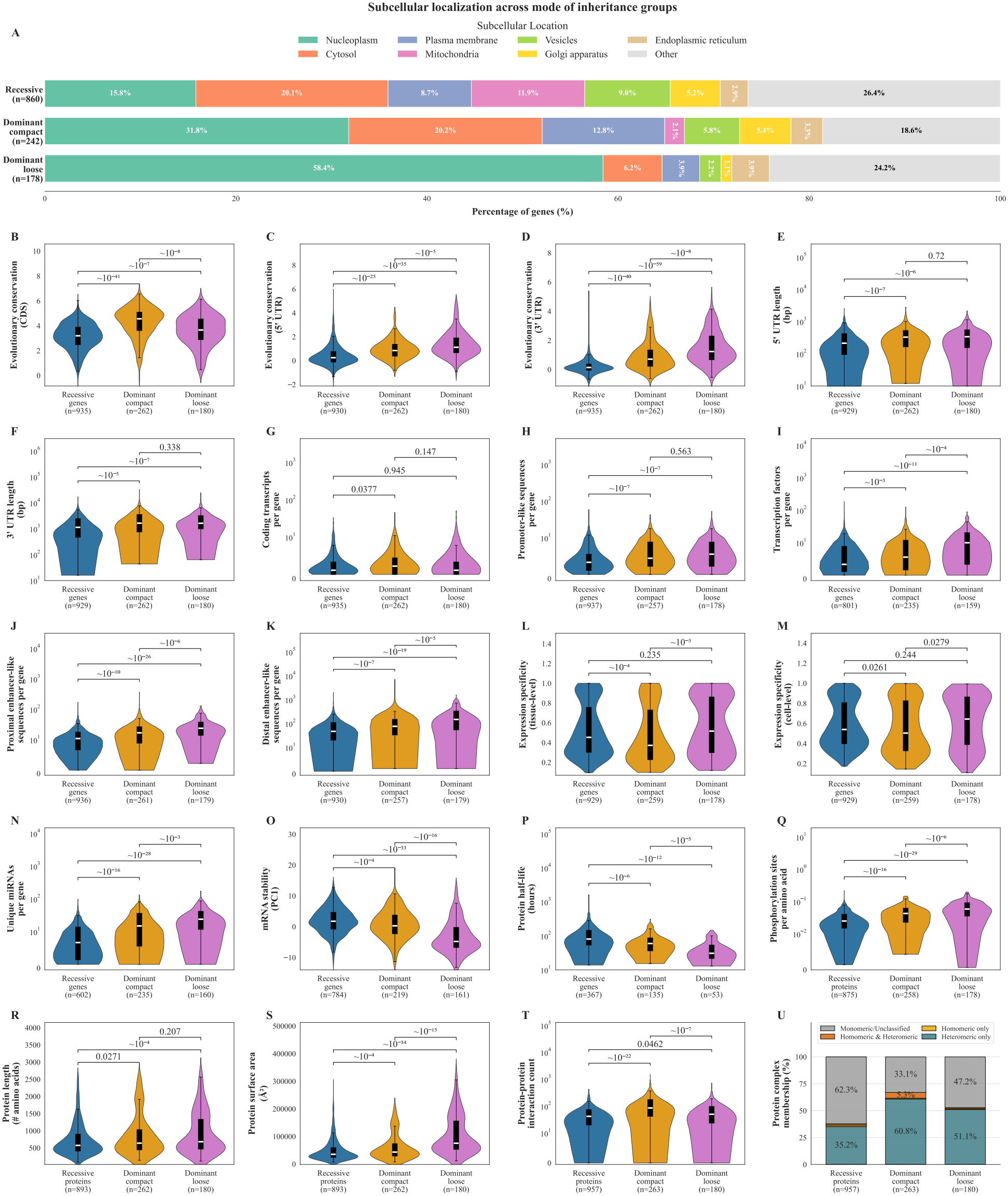
Differences between recessive, dominant compact and dominant loose genes across genomic, transcriptomic, and proteomic levels. Comparison of genes that are predominantly recessive (blue), dominant compact (orange) and dominant loose (magenta). **(A)** Top seven subcellular localizations (plus “Other”) for genes classified as dominant loose, dominant compact, or recessive. Percentages denote the proportion of annotated proteins per group, based on Human Protein Atlas data with supported or enhanced reliability**. (B)** Mean phyloP evolutionary constraint scores (100-vertebrate alignment) across coding DNA sequence (CDS). **(C-D)** Mean phyloP evolutionary constraint scores across 5’ and 3’ untranslated regions (UTRs; 100-vertebrate alignment). **(E-F)** Comparison of 5’ and 3’ untranslated region (UTR) lengths (in base pairs, log scale). **(G)** Number of coding transcripts per gene. **(H-K)** Number of ENCODE regulatory elements per gene, grouped by regulatory element type. **(L-M)** Expression specificity (Tau) at the tissue and cell levels. **(N)** Number of distinct microRNAs predicted to target each gene, based on TargetScan annotations. **(O)** Transcript stability estimated using the consensus mRNA half-life principal component (*Agarwal & Kelley, 2022*). **(P)** Protein half-lives were estimated from high-quality SILAC-based measurements, averaged across replicates (*Mathieson et al., 2018*). **(Q)** Distribution of phosphorylation sites per amino acid across inheritance groups (dbPTM data normalized by AlphaFold protein length). **(R-S)** Global structural properties from AlphaFold models. **(T)** Number of high-confidence (STRING score ≥ 700) protein–protein interaction partners per protein. **(U)** Distribution of human proteins across heteromeric, homomeric, or monomeric/unclassified complex membership categories, based on CORUM human complex annotations. All comparisons were performed using two-sided Mann-Whitney U tests. Benjamini-Hochberg-adjusted p-values are indicated above brackets.

**Supplementary Figure S5.**
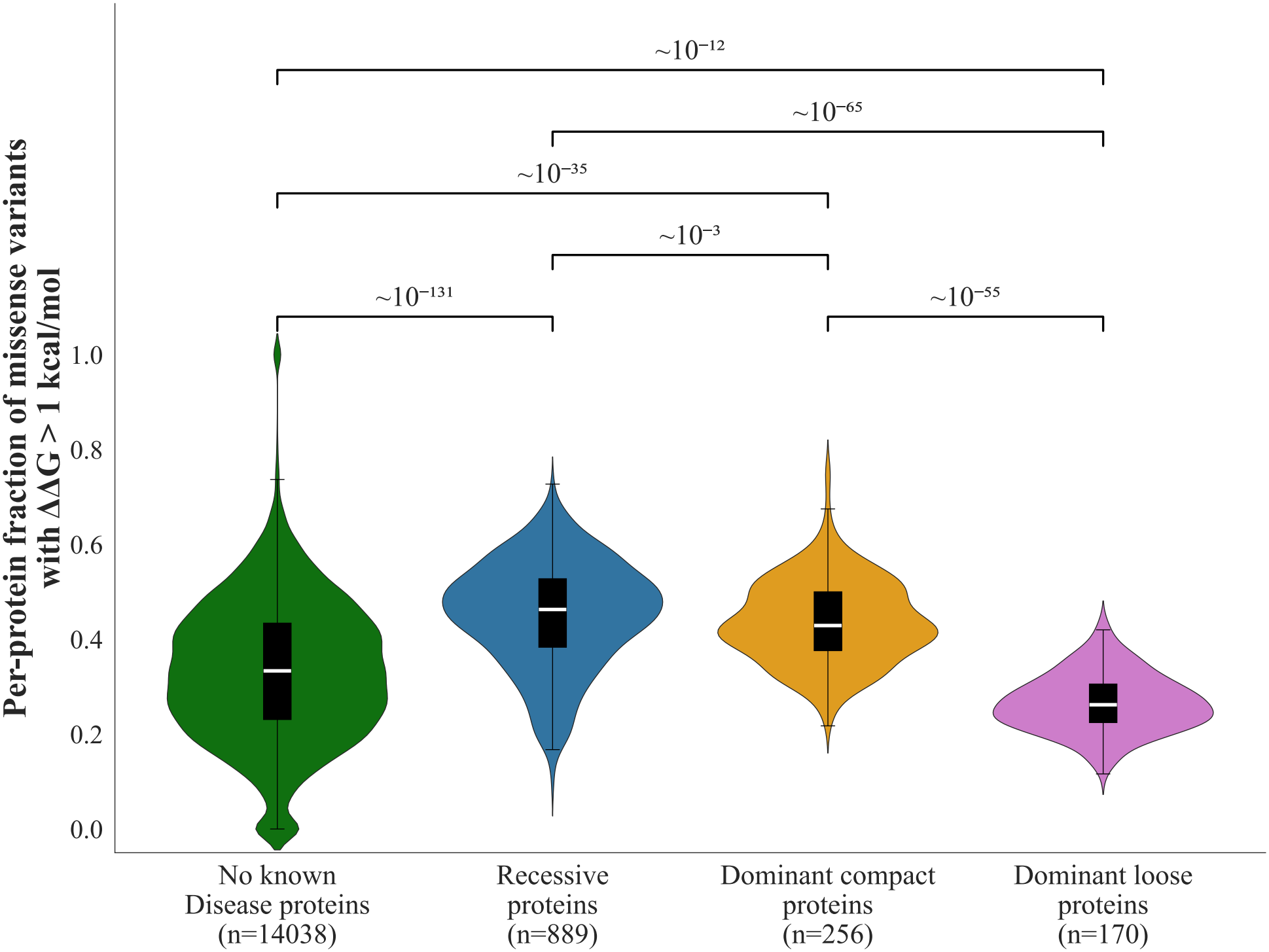
Recessive proteins exhibit greater structural fragility to single-nucleotide missense variants than dominant proteins. Mutational destabilization propensity across proteins with no known disease association (green), autosomal recessive proteins (blue), dominant compact (orange) and dominant loose (magenta). Destabilization propensity is defined as the per-protein fraction of available single-nucleotide missense variants with a predicted ΔΔG (kcal/mol) > 1 calculated on AlphaFold structures using the FoldX BuildModel protocol, based on all available missense variants from AlphaMissense. Comparisons were performed using two-sided Mann-Whitney U tests, with Benjamini-Hochberg FDR-adjusted p-values indicated above brackets.

**Supplementary Figure S6.**
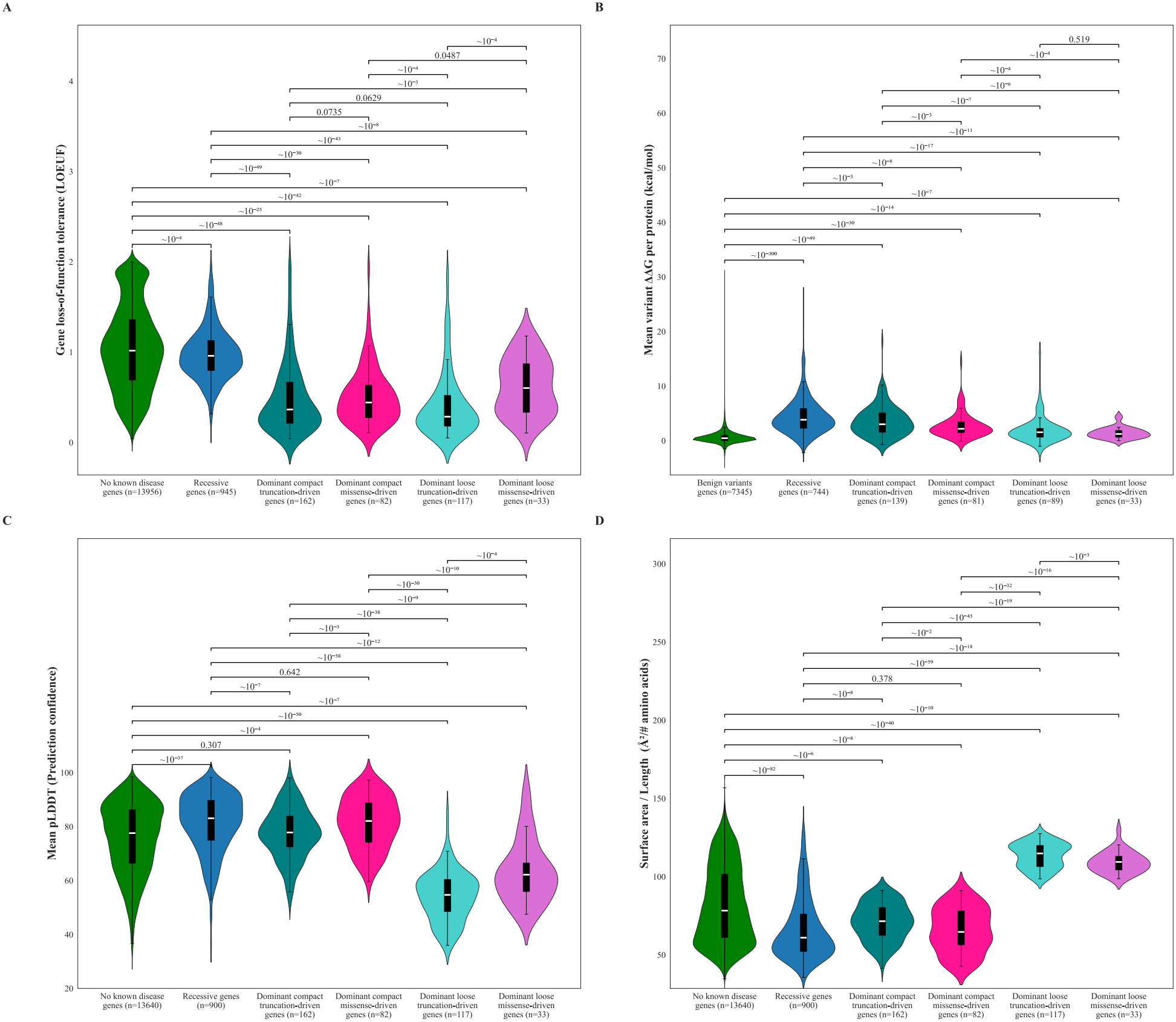
Population constraint, variant thermodynamic impact, and structural properties across gene categories. Comparison of genes that are predominantly recessive (blue), dominant compact truncation-skewed (teal), dominant compact missense-skewed (pink), dominant loose truncation-skewed (turquoise), dominant loose missense-skewed (orchid) and no-known-disease associated (green). **(A)** Loss-of-function (LoF) intolerance scores (LOEUF), representing the ratio of observed to expected LoF mutations from the gnomAD database. Values range from 0 (highly intolerant to LoF variants) to 1 (tolerant) to 2 (observed LoF variant count exceeds expectation). **(B)** Mean ΔΔG (kcal/mol) per protein for benign ClinVar missense variants and pathogenic ones across the other groups. **(C)** AlphaFold per-residue confidence scores (pLDDT) **(D)** Solvent-accessible surface area normalized by peptide length (Å²/residue). Overhead brackets display Benjamini-Hochberg FDR-adjusted *p*-values from two-sided pairwise Mann-Whitney U tests.

**Supplementary Figure S7.**
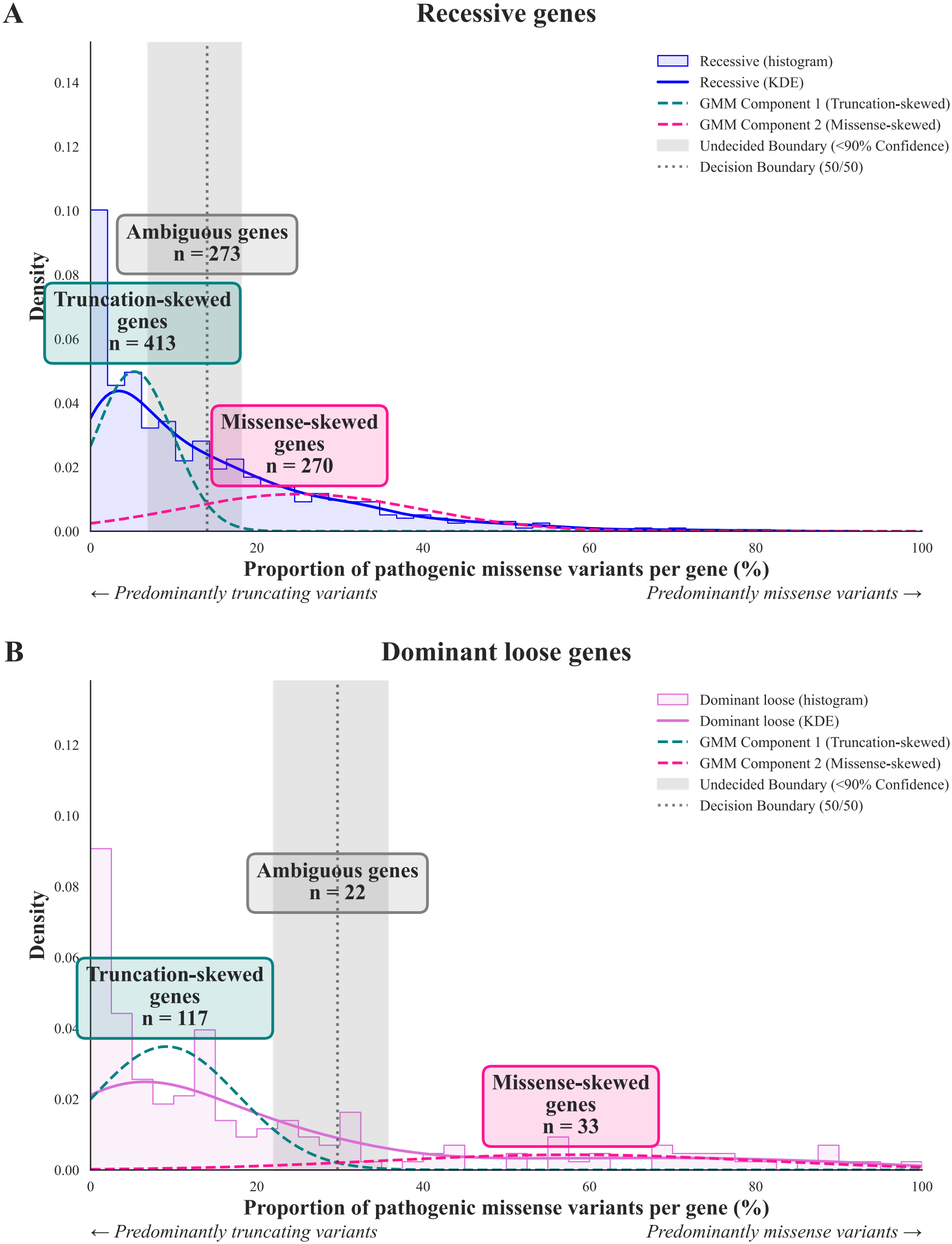
Proportion of pathogenic missense variants per gene in dominant loose and recessive genes. Distribution of the proportion of pathogenic and likely pathogenic ClinVar missense variants per gene across recessive genes **(A)** and dominant loose genes **(B)**.

**Supplementary Figure S8.**
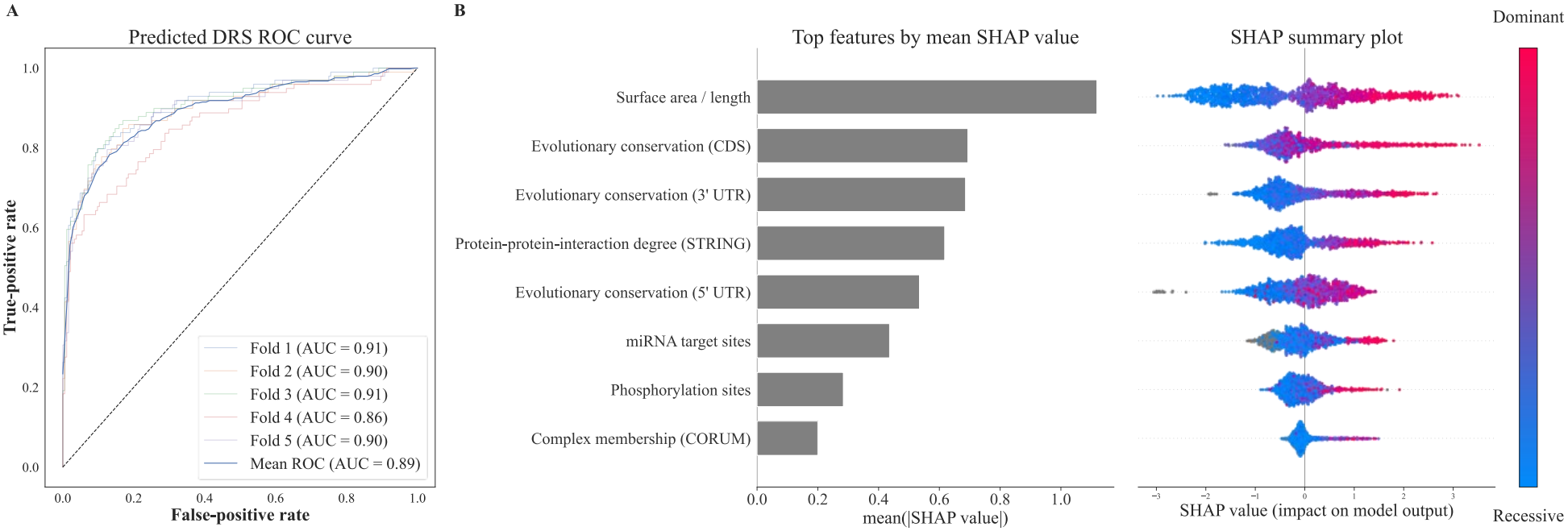
Predictive performance of the inheritance mode model excluding gene constraint and dosage metrics. **(A)** Receiver operating characteristic (ROC) curves for fivefold stratified cross-validation of the XGBoost classifier trained on genes with known Dominant-Recessive Scores (DRS). **(B)** SHAP feature importance analysis. The bar plot (left) ranks features by their mean absolute SHAP value, representing overall contribution to the model. The beeswarm plot (right) illustrates the distribution, direction, and magnitude of each feature’s impact on the predicted DRS. Feature descriptions are provided in Supplementary Table S6.

